# Consensus and Robustness of Tumour versus Normal Gene Expression across Public Datasets in Three Gynaecological Cancers

**DOI:** 10.64898/2026.12.10.773140

**Authors:** Hemant Deshpande, Sanika Misar, Jacob Ebnezer, Nidhi Aggarwal

## Abstract

**Background:** Many public gene expression studies of cervical, ovarian and endometrial cancer exist, but how many can answer the tumour-against-normal question, and how far they agree, is rarely reported for all datasets together.

**Methods:** Every Gene Expression Omnibus series found was assessed as one or more dataset units, each given one of five levels stating whether it can answer the question. Units were analysed under rules fixed in a dated record, with every deviation recorded, and combined by robust rank aggregation, with one vote per patient source. Robustness was tested by sensitivity, leave-out and gene-universe checks, and the consensus lists were tested in TCGA tumours against GTEx and TCGA normals by a pre-set test.

**Results:** Of 131 units from 116 series, 43 could vote: 21 of 56 cervical, 17 of 44 ovarian and 5 of 31 endometrial units; 17 endometrial units were treatment experiments, and 17 units repeated the patients of another unit. The consensus held 483 up and 508 down cervical genes, 457 and 459 ovarian genes, and 111 and 24 endometrial genes. Down lists were less robust than up lists; in ovarian cancer the down genes differed strongly with the kind of normal tissue, and the endometrial result depended strongly on single datasets. All eight validation tests were met; the endometrial down list passed narrowly.

**Conclusions:** Public data support cervical and ovarian tumour-against-normal lists whose direction holds in independent tissue, but only a thin, dataset-dependent endometrial list; ovarian down genes depend on the kind of normal tissue.

## Introduction

Cervical, ovarian and endometrial cancers together account for a large share of the cancer burden in women worldwide [1]. Their molecular landscapes have been described in large cohorts, including The Cancer Genome Atlas (TCGA) studies of each cancer and a joint analysis of the gynaecological and breast cancers [2–5]. Alongside these cohorts, the Gene Expression Omnibus (GEO) holds many smaller studies of each cancer [6], deposited by different laboratories over two decades, on different platforms and for different purposes.

These public studies are often combined to identify genes that differ between tumour and normal tissue. Combining them is attractive because each study is small, but it raises questions that are rarely answered together: how many of the deposited studies can in fact answer a tumour-against-normal question; whether the same patients appear in more than one deposit; what kind of normal tissue each study used; and how much the combined result depends on these choices [7–9]. Lists of genes derived from expression data are also known to change with the data that enter them [10].

This study set out to give a transparent picture of the existing GEO data for the three cancers. Every series found was recorded with a level that states whether, and how, it can answer the tumour-against-normal question, together with the reason. The units that could answer it were analysed one by one under rules fixed in advance, and their results were combined by robust rank aggregation [11], with each patient source given one vote. The consensus lists were then examined for their robustness to the choices that enter them, and tested in independent tumour and normal tissue from TCGA and the Genotype-Tissue Expression project (GTEx) [12, 13]. The aim was not to propose new biomarkers but to state what the public data can answer, where the datasets agree, and how far that agreement holds.

## Methods

### Dataset search and census

Candidate series were taken from a census of GEO series for cervical, ovarian and endometrial cancer, extended by dated searches of GEO through the NCBI E-utilities: for endometrial cancer on 2 November 2026, and for cervical and ovarian cancer on 10 November 2026. The records returned by the cervical and ovarian searches were screened twice, the second time independently of the first, and candidate series were confirmed from their series matrices. The datasets were collected in two rounds and analysed under the same fixed rules; they are presented here as one cohort. As fixed in the protocol, the endometrial GEO search was repeated once, on 30 November 2026, before the manuscript was written; the one usable series it found (GSE327792) was taken through every step under the same rules, and the endometrial analyses were run again. Every series and unit, with its level and the reason for it, is listed in Supplementary Table S1.

### Dataset units and levels

A series that held more than one platform or more than one tissue compartment was split into dataset units, one per platform or compartment. Each unit was assigned one of five levels, which state whether and how it can answer the tumour-against-normal question: level 1, usable (analysed and kept); level 2, valid but limited, for example fewer than three samples on one side, pooled samples, normal tissue represented by cultured cells, or a failed acceptance test (analysed; used in a sensitivity run only); level 3, the same patients or arrays as another unit (analysed where possible and shown; counted with the related units as one source); level 4, a different question, namely precancer against normal or treated against untreated (not analysed); and level 5, no method could use the data, for example DNA rather than RNA, tumour and normal on different platforms, or only one side present (not analysed). The guiding rule was to keep a unit wherever a valid comparison was possible and to exclude it only where no method could use the data.

### Acceptance tests

Acceptance tests compared analysed units with reference units of the same cancer from other laboratories, and their outcome was one of the pieces of evidence from which levels were decided. A unit passed when the Pearson correlation of its log2 fold changes with those of at least one reference exceeded 0.2 over the genes measured in both, and when each marker gene it measured changed in the expected direction. The references and markers were, for cervical cancer, GSE29570 and GSE63514, with CDKN2A and MCM2 up and MAL down; for ovarian cancer, GSE18520 and the epithelial part of GSE38666, with PAX8, WFDC2 and TOP2A up; and for endometrial cancer, the endometrial part of GSE63678, or another endometrial unit from a different laboratory that had itself passed against it, with TOP2A and MKI67 up. The endometrial test was fixed on 2 November 2026, before any of the endometrial series found by the dated search had been analysed; for the series of the second collection round, the cervical and ovarian tests were fixed before any of these series was analysed. One deviation was decided after results had been seen: for an ovarian unit whose normals are all fallopian tube, PAX8 and WFDC2 were recorded but not judged, because both are expressed in normal fallopian-tube epithelium, while TOP2A still had to be higher and the correlation rule was unchanged; three voting units of the main run depend on this decision. Because the marker genes were used to accept units, their direction in those units is a consequence of the tests and is not presented as a finding.

### Sample assignment and sample screens

For each unit, samples were assigned to the tumour or the normal group from the fields of the GEO series matrix, by rules written in a per-unit design file before analysis; every sample left out was recorded with its reason. Paired designs were used where a patient identifier linked tumour and normal samples.

A leave-one-out screen tested whether any sample clearly contradicted its group label. In each analysed unit with at least three samples on each side and at least one gene at an adjusted p-value below 0.05, each sample was set aside in turn; the 500 genes with the largest absolute Welch t statistic between tumour and normal were chosen without it, and the sample’s score was the number of these genes on which it lay nearer to its own group’s mean than to the other group’s. A sample scoring below 50 of 500 was left out, the unit was analysed again, and the results with all samples were kept as sensitivity results. This rule and its cut-off were chosen after the data of the first endometrial units had been seen, and were then fixed for every other unit before any of its scores was computed. A separate quality-control screen was run within each group of at least four included samples: a sample was flagged when its median correlation with the other samples of its group fell below the group’s median of these values by more than the larger of four median absolute deviations and 0.05. No sample flagged by this screen was removed; all are listed in Supplementary Table S2.

Histotypes were pooled within each unit; no histotype term entered any model, and the recorded histotype composition of each voting unit is given in Supplementary Table S3.

### Differential expression within each unit

Each unit was analysed on its own, from CEL files, series-matrix values or a supplementary table of the series. The value scale of each unit was examined and recorded in its design file before analysis: values already on a log2 scale were used as deposited; raw intensities were log2-transformed and quantile-normalised; Affymetrix CEL files were processed by robust multi-array average [14] with the oligo package [15]; and the base-10 logarithmic values of GSE6008 were placed on a log2 scale, the transformation being inferred from the submitters’ description of their processing [16]. Identifiers were converted to gene symbols from the platform table or with org.Hs.eg.db [17]; where several probes measured one gene, the probe with the highest mean value was kept, and in count data, rows that reached the same gene were summed.

Microarray and FPKM values were analysed with limma [18], with group as the only term, or with patient and group for paired designs, and empirical Bayes moderation with robust estimation. Read counts were analysed with DESeq2 [19]: genes with at least 10 counts in at least as many samples as the smaller group held were kept, the Wald test compared tumour with normal with independent filtering switched off, and log2 fold changes were shrunk with apeglm [20]. In every unit, p-values were adjusted by the Benjamini-Hochberg method over all genes tested [21], and a gene was called significant at an adjusted p-value below 0.05. Every results file was checked against a fixed file specification before it was written. Gene names were harmonised across units before aggregation with a fixed map built from org.Hs.eg.db and the HGNC gene set [22]: each name was mapped to the gene whose official symbol it is, otherwise to the gene of which it is an unambiguous alias or previous symbol, and was otherwise left as given; names that spreadsheet software had turned into dates were restored or removed [23].

### Shared patients and sources

Units that share patients or arrays were counted as one source, so that each source cast one vote in the consensus. Within a source, the vote went to the largest unit that compares the same tissue compartment; the other units were analysed and shown but did not vote. The sources and the role of each unit in each run are given in Supplementary Table S4. Three ovarian voting units from one laboratory use normal surface-epithelium samples from the same women but different tumours; they were kept as three sources, and their effect was tested in runs in which they were merged into one source.

### Consensus by robust rank aggregation

The per-unit results were combined for each cancer by robust rank aggregation [11], using without change the aggregation function of a companion analysis of benign gynaecological conditions [24]. Up genes (log2 fold change above 0) and down genes (below 0) were aggregated separately, with an unsigned run as a cross-check. A unit contributed only if its results held at least 1,000 usable genes and at least one gene at an adjusted p-value below 0.05. In strict mode, each list ranked its genes at an adjusted p-value below 0.05 and entered only if it held at least 25 of them; in inclusive mode, each list ranked its first 500 genes by p-value. Each aggregation needed at least two contributing lists. Robust rank aggregation scores were adjusted by the Benjamini-Hochberg method, and the consensus reported here is the strict-mode consensus at an adjusted p-value below 0.05 (Supplementary Tables S5 to S8). The main run used the units at levels 1 and 3; a sensitivity run added the level-2 units.

Robust rank aggregation scores each gene against a universe of N genes, which in the main run was the union of the genes in the submitted lists. The strict lists were recomputed under four further choices of N: every gene measured in any voting unit; the median number of genes measured per voting unit; each list against the genes measured in its unit; and each list against the genes of its own input file. A gene that stayed significant under all five choices was assigned to the robust core (Supplementary Tables S9 and S10).

### Robustness checks

Sensitivity runs added the level-2 units; merged the three ovarian units that share normal samples into one source, with and without level 2; left out the units of one ovarian laboratory; restricted the ovarian normals to fallopian-tube tissue or to ovary and surface-epithelium tissue; and changed the sample set of single units (for example, a unit analysed with all its normal samples, or without samples of uncertain type). In ovarian cancer, every pair of voting units was left out in turn (Supplementary Table S11); in endometrial cancer, each of the five voting sources was left out in turn (Supplementary Table S12), and the agreement between sources was measured by the correlation of their log2 fold changes over shared genes (Supplementary Table S13).

### Protein interaction networks

Each consensus list was submitted to STRING version 12 [25] (human, minimum combined confidence 0.700); edges were kept only between mapped query genes, and STRING gave the expected number of edges and its p-value. A STRING match was accepted only when the protein’s preferred name was the current, a previous or an alias symbol of the same HGNC record as the query; ambiguous names were left unmapped. The same queries for the gene sets of the companion analysis were repeated first as a control. Six node-ranking methods of the cytoHubba type [26] were computed in R with igraph [27]: degree, maximum neighbourhood component, density of maximum neighbourhood component, maximal clique centrality, closeness and betweenness. Tied genes shared the smallest rank, and a hub gene was a gene in the top 10 of at least three of the six methods (Supplementary Tables S14 and S15). Besides the main consensus lists, networks and over-representation were computed for four further gene sets: a wider sensitivity set of each cancer (genes of the main run with an unadjusted aggregation score below 0.05, the rule of the companion analysis); the ovarian consensus genes also significant in the same direction in one fallopian-tube unit (GSE137238) and one normal-ovary unit (GSE6008); the endometrial consensus genes significant in the same direction in all five sources; and the endometrial up genes kept in every leave-one-source-out run.

### Functional enrichment

Over-representation was tested with g:Profiler [28] through gprofiler2 [29] (data version e114_eg62_p19_9dc92ac8), against Gene Ontology biological process, molecular function and cellular component, KEGG, Reactome and WikiPathways, with g:SCS correction and a threshold of 0.05. For each cancer, the background was the gene universe of the main unsigned run. The g:Profiler results were tested again by a second route with different annotation and separate code: a one-sided hypergeometric test on the KEGG (legacy), Reactome and WikiPathways collections of msigdbr [30] and Gene Ontology annotation from org.Hs.eg.db, testing sets of 2 to 5,000 genes, with Benjamini-Hochberg adjustment. A g:Profiler term was called confirmed when the second route gave an adjusted p-value below 0.05, and not testable when the term was absent from the second route’s annotation or outside its size range (Supplementary Tables S16 and S17).

Gene set enrichment analysis [31] was run with fgsea [32] on one ranked list per cancer: the genes of the main unsigned run, ranked by the sign of their median log2 fold change across the voting units multiplied by the negative log10 of their robust rank aggregation score. The two units that vote but contribute no gene were left out of the ranking. Hallmark [33], KEGG (legacy) and Gene Ontology biological process gene sets of 10 to 500 genes were tested (random seed 42; 10,000 initial permutations). Because the aggregation score is capped at 1, most genes have a ranking value of 0; this analysis is therefore a rank-based view of the same evidence as the over-representation analysis and not an independent confirmation of it, and the Gene Ontology results were treated as supporting evidence only (Supplementary Tables S18 and S19).

### External validation in TCGA and GTEx

The six main consensus lists were tested in TCGA primary tumours against GTEx normal tissue, obtained through recount3 [12, 13, 34], by a test whose points were fixed and recorded before any data were downloaded. Tumours were TCGA primary tumours of cervical, ovarian and endometrial cancer (all histotypes, one sample per patient), and normals were GTEx cervix (ectocervix and endocervix), ovary and uterus (one sample per donor). Endometrial tumours were also compared with TCGA’s own endometrial normals, as a co-primary contrast, and cervical tumours with TCGA’s three cervical normals, as a descriptive contrast. A contrast of ovarian tumours against GTEx fallopian tube, foreseen if at least 10 donors were available, was not made because GTEx holds 9 fallopian-tube samples. Sensitivity contrasts were restricted to squamous cervical tumours, ovarian serous tumours of grade G2 to G4 and endometrioid endometrial tumours. Coverage counts were converted to read counts by the average mapped read length of each sample, genes were named from Ensembl identifiers by the same route as the count units of the cohort, and each contrast was analysed with DESeq2 with apeglm shrinkage, unpaired, with group as the only term.

For each list and contrast, direction agreement (M1) was the share of the measured list genes whose log2 fold change had the list’s sign, with a Wilson 95% interval [35]; background agreement was the same share among all genes of the universe, that is, the genes of the list’s strict aggregation measured in the contrast; significant agreement (M2) was the share with an adjusted p-value below 0.05 and the list’s sign; and the random-set p-value (M3) was (k + 1)/10,001, where k is the number of 10,000 random gene sets of the list’s size drawn from the universe with at least as many genes of the list’s sign [36]. A list was supported when M1 was at least 0.80 and M3 was below 0.05/m, with m = 8 verdict tests (threshold 0.00625). A signature score (M4) was computed as a descriptive measure. A second analysis by separate code, with limma-voom and TMM normalisation [37, 38], was compared with the DESeq2 analysis against a tolerance fixed before it was run. No validation result changed any consensus list, level or vote. The results for every list and contrast are given in Supplementary Table S20.

### Quality checks and reproducibility

All rules were fixed in a dated decision record before the data they govern were analysed; any later change was recorded with its date and with whether it was made before or after the data concerned were seen. Every run was logged with the checksums of its script, inputs and outputs. Every voting unit added in the second collection round was analysed a second time with separately written code, and every sample map of that round was rebuilt from the GEO files by separate code. The aggregation was reproduced from its inputs, and the networks, gene sets, tables and figures were recomputed from their inputs. The protocol foresaw one query date for STRING and g:Profiler; as a deviation, both services were queried again for all sets on 30 November 2026, after the correction of STRING name matching described above, and on 2 December 2026, after the last endometrial dataset had entered. The results of these online services and the permutation statistics of the gene set enrichment analysis could not be recomputed offline and were taken as given.

The analyses were run in R 4.5.1 [39] with GEOquery 2.78.0 [40], limma 3.66.0, DESeq2 1.50.2, apeglm 1.32.0, oligo 1.74.0, org.Hs.eg.db 3.22.0, RobustRankAggreg 1.2.1, igraph 2.3.4, gprofiler2 0.2.4, msigdbr 26.1.1, fgsea 1.36.2, recount3 1.20.0, SummarizedExperiment 1.40.0 and edgeR 4.8.2. The names used for units, runs and lists are identical across the supplementary files (Supplementary Table S21).

## Results

### What the public data can answer

The search and census gave 116 GEO series, split into 131 dataset units: 47 series and 56 units for cervical cancer, 41 and 44 for ovarian cancer, and 30 and 31 for endometrial cancer; two series held samples of two cancers (Fig. 1a; Supplementary Table S1). Of the 131 units, 43 could vote on the tumour-against-normal question: 21 cervical, 17 ovarian and 5 endometrial units; in addition, one cervical and one ovarian unit took part in the vote but had no gene at an adjusted p-value below 0.05 and added nothing to the consensus. By level, the cervical units were 20, 13, 6, 4 and 13 at levels 1 to 5, the ovarian units 15, 12, 11, 1 and 5, and the endometrial units 5, 5, 0, 17 and 4 (Fig. 1b). The quality-control screen flagged 81 sample entries in 36 sample sets (35 analysed units and one sensitivity sample set); all were kept (Supplementary Fig. S1).

**Fig. 1.**
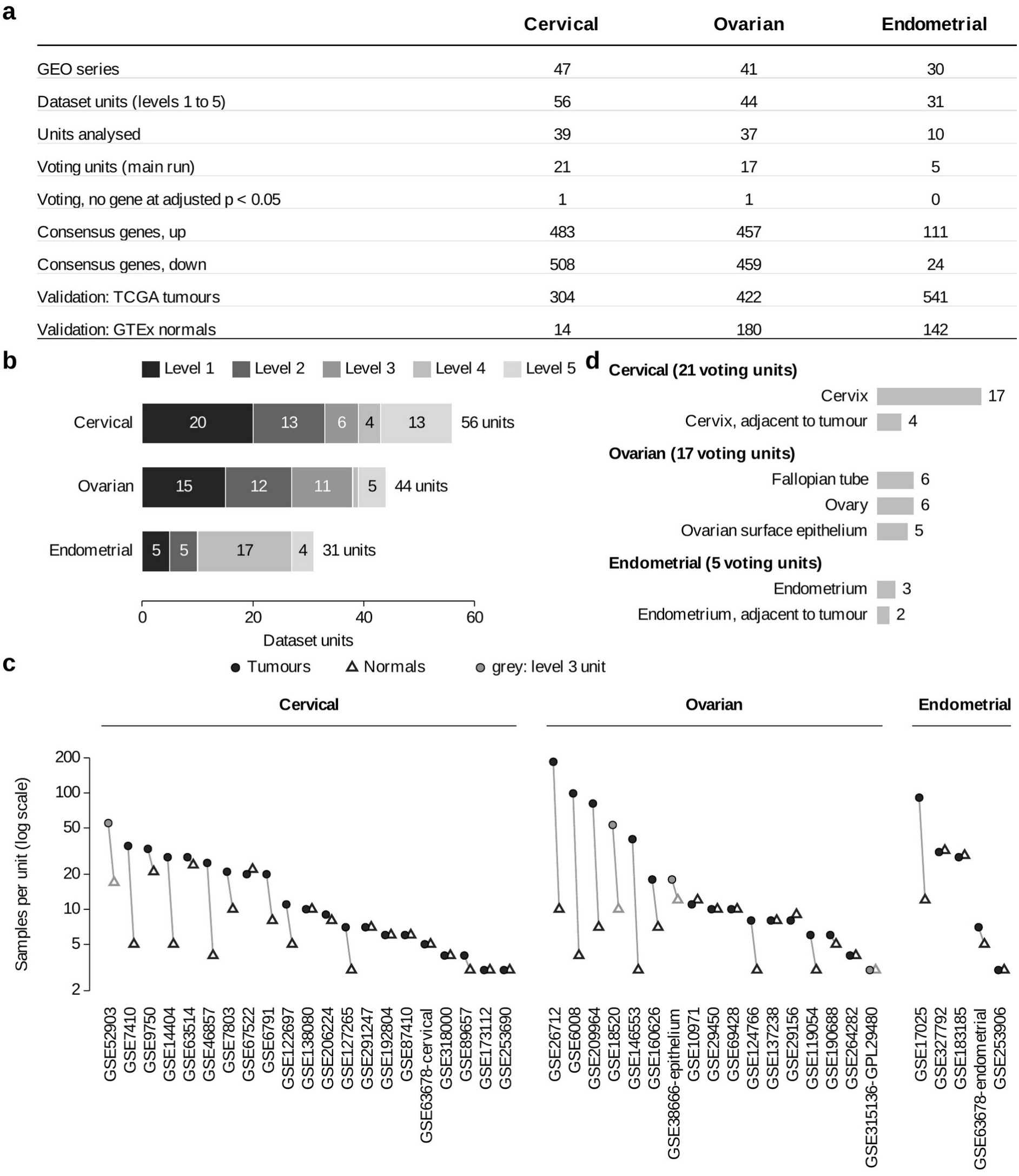
Cohort of the three cancers. a, Numbers per cancer: GEO series and dataset units (all five levels), units analysed, and voting units of the main run (levels 1 and 3), from the cohort table (Supplementary Table S1); strict consensus genes (robust rank aggregation of the voting units’ gene lists, Benjamini-Hochberg adjusted p < 0.05), from Supplementary Tables S6 to S8; TCGA tumours and GTEx normals of the main external-validation contrast (recount3), from Table 1. Cervical, 47 series, 56 units, 39 analysed, 21 voting units (plus 1 unit that takes part in the vote but has no gene at adjusted p < 0.05); 483 up and 508 down genes; 304 TCGA tumours and 14 GTEx normals. Ovarian, 41 series, 44 units, 37 analysed, 17 voting units (plus 1 unit that takes part in the vote but has no gene at adjusted p < 0.05); 457 up and 459 down genes; 422 TCGA tumours and 180 GTEx normals. Endometrial, 30 series, 31 units, 10 analysed, 5 voting units; 111 up and 24 down genes; 541 TCGA tumours and 142 GTEx normals. b, Dataset units by level (level definitions in Methods); the roles in the main run stated below are those of the cohort table. Cervical: 56 units (20 at level 1; 13 at level 2; 6 at level 3; 4 at level 4; 13 at level 5). The 21 voting units are all 20 level-1 units and 1 level-3 unit; 1 level-3 unit takes part in the vote but has no gene at adjusted p < 0.05; 4 level-3 units do not vote themselves, because their source is represented in the vote by another of its units (for 1 of them, by the unit with no gene at adjusted p < 0.05). Ovarian: 44 units (15 at level 1; 12 at level 2; 11 at level 3; 1 at level 4; 5 at level 5). The 17 voting units are 14 of the 15 level-1 units and 3 level-3 units; 1 level-1 unit takes part in the vote but has no gene at adjusted p < 0.05; 7 level-3 units do not vote themselves, because their source is represented in the vote by another of its units; 1 level-3 unit was not analysed. Endometrial: 31 units (5 at level 1; 5 at level 2; 0 at level 3; 17 at level 4; 4 at level 5). The 5 voting units are all 5 level-1 units. Level-2 units are not in the main run; level-4 and level-5 units are not analysed. A unit that takes part in the vote but has no gene at adjusted p < 0.05 adds nothing to the consensus and is not counted as a voting unit. Numbers are printed inside a bar segment where it is wide enough. c, Tumour samples (filled circles; fill shade, level of the unit: dark, level 1; grey, level 3) and normal samples (open triangles; outline shade, level) included per voting unit, joined by a grey line; log scale (3 to 185 samples per group). Units ordered by cancer, then by decreasing number of tumours; their GEO platforms are given in Supplementary Table S1. Cervical, 21 units, median 10 tumours and 6 normals per unit; Ovarian, 17 units, median 10 tumours and 7 normals per unit; Endometrial, 5 units, median 28 tumours and 12 normals per unit. d, Voting units by kind of normal tissue. The kind was read from the normal-tissue entry of each unit’s design file; where that entry is not stated (11 cervical units), from the GEO sample description; for GSE137238, whose design file gives only "NORMAL TISSUE", from the reason recorded for its level. Cervix and endometrium: "stated as adjacent to the tumour" when the text contains "adjacent", "paracancer" or "nontumor"; otherwise "adjacency not stated", which does not mean that the normals came from other donors. Cervical: Cervix, adjacency not stated, 17; Cervix, stated as adjacent to the tumour, 4. Ovarian: Fallopian tube, 6; Ovary, 6; Ovarian surface epithelium, 5. Endometrial: Endometrium, adjacency not stated, 3; Endometrium, stated as adjacent to the tumour, 2. In the panel, "Cervix" and "Endometrium" alone stand for adjacency not stated, and "adjacent to tumour" for stated as adjacent to the tumour

**Table 1.** External validation of the consensus lists in TCGA tumours against GTEx and TCGA normals.

| **List** | **Contrast** | **Row type** | **Tumours** | **Normals** | **Measured / list genes** | **Direction agreement (M1)** | **95% Wilson interval** | **Background agreement** | **Significant agreement (M2)** | **Random-set p (M3)** | **Verdict** | **Note** |
|---|---|---|---|---|---|---|---|---|---|---|---|---|
| Cervical up | TCGA cervical tumours vs GTEx cervix | Verdict | 304 | 14 | 481 of 483 | 0.990 | 0.976 to 0.996 | 0.666 | 0.965 | 1/10,001 | Supports |  |
| Cervical up | TCGA cervical tumours vs TCGA cervical normals | Descriptive | 304 | 3 | 481 of 483 | 0.990 | 0.976 to 0.996 | 0.674 | 0.888 | 1/10,001 | No verdict test | <sup>b</sup> |
| Cervical up | TCGA cervical squamous tumours vs GTEx cervix | Sensitivity | 252 | 14 | 481 of 483 | 0.990 | 0.976 to 0.996 | 0.661 | 0.969 | 1/10,001 | No verdict test |  |
| Cervical down | TCGA cervical tumours vs GTEx cervix | Verdict | 304 | 14 | 508 of 508 | 0.835 | 0.800 to 0.864 | 0.559 | 0.793 | 1/10,001 | Supports |  |
| Cervical down | TCGA cervical tumours vs TCGA cervical normals | Descriptive | 304 | 3 | 498 of 508 | 0.853 | 0.820 to 0.882 | 0.506 | 0.655 | 1/10,001 | No verdict test | <sup>b</sup> |
| Cervical down | TCGA cervical squamous tumours vs GTEx cervix | Sensitivity | 252 | 14 | 508 of 508 | 0.839 | 0.804 to 0.868 | 0.574 | 0.807 | 1/10,001 | No verdict test |  |
| Ovarian up | TCGA ovarian tumours vs GTEx ovary | Verdict | 422 | 180 | 456 of 457 | 0.989 | 0.975 to 0.995 | 0.685 | 0.989 | 1/10,001 | Supports |  |
| Ovarian up | TCGA ovarian serous grade G2-G4 tumours vs GTEx ovary | Sensitivity | 411 | 180 | 456 of 457 | 0.989 | 0.975 to 0.995 | 0.685 | 0.989 | 1/10,001 | No verdict test |  |
| Ovarian down | TCGA ovarian tumours vs GTEx ovary | Verdict | 422 | 180 | 449 of 459 | 0.949 | 0.924 to 0.966 | 0.568 | 0.942 | 1/10,001 | Supports |  |
| Ovarian down | TCGA ovarian serous grade G2-G4 tumours vs GTEx ovary | Sensitivity | 411 | 180 | 448 of 459 | 0.953 | 0.929 to 0.969 | 0.570 | 0.944 | 1/10,001 | No verdict test |  |
| Endometrial up | TCGA endometrial tumours vs GTEx uterus | Verdict | 541 | 142 | 111 of 111 | 1.000 | 0.967 to 1.000 | 0.848 | 1.000 | 1/10,001 | Supports |  |
| Endometrial up | TCGA endometrial tumours vs TCGA endometrial normals | Verdict, co-primary | 541 | 35 | 111 of 111 | 1.000 | 0.967 to 1.000 | 0.810 | 1.000 | 1/10,001 | Supports |  |
| Endometrial up | TCGA endometrioid tumours vs GTEx uterus | Sensitivity | 405 | 142 | 111 of 111 | 1.000 | 0.967 to 1.000 | 0.845 | 1.000 | 1/10,001 | No verdict test |  |
| Endometrial down | TCGA endometrial tumours vs GTEx uterus | Verdict | 541 | 142 | 24 of 24 | 1.000 | 0.862 to 1.000 | 0.803 | 1.000 | 46/10,001 = 0.0045995 | Supports | <sup>a</sup> |
| Endometrial down | TCGA endometrial tumours vs TCGA endometrial normals | Verdict, co-primary | 541 | 35 | 24 of 24 | 1.000 | 0.862 to 1.000 | 0.786 | 1.000 | 31/10,001 = 0.0030997 | Supports |  |
| Endometrial down | TCGA endometrioid tumours vs GTEx uterus | Sensitivity | 405 | 142 | 24 of 24 | 1.000 | 0.862 to 1.000 | 0.812 | 1.000 | 70/10,001 = 0.0069993 | No verdict test |  |
| Endometrial up core | TCGA endometrial tumours vs GTEx uterus | Secondary | 541 | 142 | 26 of 26 | 1.000 | 0.871 to 1.000 | 0.848 | 1.000 | 138/10,001 = 0.013799 | No verdict test | <sup>c</sup> |
| Endometrial up core | TCGA endometrial tumours vs TCGA endometrial normals | Secondary | 541 | 35 | 26 of 26 | 1.000 | 0.871 to 1.000 | 0.810 | 1.000 | 44/10,001 = 0.0043996 | No verdict test | <sup>c</sup> |
| Endometrial up core | TCGA endometrioid tumours vs GTEx uterus | Secondary | 405 | 142 | 26 of 26 | 1.000 | 0.871 to 1.000 | 0.845 | 1.000 | 141/10,001 = 0.014099 | No verdict test | <sup>c</sup> |

Supports: M1 >= 0.80 and M3 p < 0.05 / m, with m = 8 verdict tests (threshold 0.00625). Direction agreement (M1): share of measured list genes with the list's sign. Background agreement: the same share among all genes of the universe, that is, all genes ranked in the list's rank aggregation (main run, strict mode) that are measured in that contrast, including the list's own genes. Significant agreement (M2): share with adjusted p < 0.05 and the list's sign; descriptive. Random-set p (M3): (k + 1) / 10,001, where k is the number of the 10,000 random gene sets, each of the list's size and drawn from the universe, with at least as many genes of the list's sign.
<sup>a</sup> Endometrial down, TCGA endometrial tumours vs GTEx uterus: random-set p (M3) 0.0045995 is below the threshold 0.00625, but the verdict depends on how fold changes are estimated: a check with fold changes shrunk with a normal prior gave 0.0065993, and the contrast restricted to endometrioid tumours gives 0.0069993; both are above the threshold.
<sup>b</sup> TCGA cervical tumours vs TCGA cervical normals: only 3 TCGA cervical normals; descriptive row without a verdict test.
<sup>c</sup> Endometrial up core (26 genes): random-set p (M3) is descriptive; no verdict test.

The units that could not vote did so for recorded reasons. All 17 endometrial units at level 4 were treatment experiments, treated against untreated (15 human and 2 mouse); at level 4 there were also three cervical treatment experiments, one cervical precancer comparison and one ovarian treatment experiment. Six cervical and eleven ovarian units held the same patients or arrays as another unit: 17 units in 5 sources, each source represented in the vote by at most one unit (Supplementary Fig. S2). The 43 voting units held 1,068 tumours and 380 normals: 340 tumours and 179 normals for cervical cancer, 568 and 120 for ovarian cancer, and 160 and 81 for endometrial cancer, with a median of 10, 10 and 28 tumours and 6, 7 and 12 normals per unit (Fig. 1c). The normal tissue of the voting units was cervix in all cervical units (stated as adjacent to the tumour in 4), fallopian tube in 6, ovary in 6 and ovarian surface epithelium in 5 ovarian units, and endometrium in all endometrial units (stated as adjacent in 2) (Fig. 1d). The histotype was not recorded in the deposited records of 8 of 21 cervical, 3 of 17 ovarian and 3 of 5 endometrial voting units, and more than one histotype was recorded in 2, 3 and 2 units (Supplementary Table S3).

### Consensus genes

The strict consensus held 483 up and 508 down genes for cervical cancer, 457 up and 459 down genes for ovarian cancer, and 111 up and 24 down genes for endometrial cancer (Fig. 2a; Supplementary Tables S6 to S8). For the median consensus gene, the number of units significant in the same direction, against the number of units measuring the gene, was 13 of 20 (cervical up), 10 of 19 (cervical down), 10 of 16 (ovarian up), 10 of 17 (ovarian down), 4 of 5 (endometrial up) and 5 of 5 (endometrial down). The median log2 fold change of the consensus genes was 1.18 and -1.08 (cervical), 1.31 and -1.43 (ovarian) and 2.17 and -2.22 (endometrial). Two ovarian down genes, PROK1 and DSC3, had a positive median log2 fold change across the units. Single units could disagree with the consensus: in one small cervical unit, GSE173112 (3 tumours and 3 normals), 203 of the 488 cervical down genes it measured had a positive log2 fold change, 23 of them significant, against a median share of 0.03 over the cervical units and directions. The highest-ranked up genes were CDKN2A and MCM2 (cervical), TPX2 and PTTG1 (ovarian) and TOP2A and HK2 (endometrial), and the highest-ranked down genes were GSTM5 and CGNL1 (cervical), GPRASP1 and ABCA8 (ovarian) and CBX7 and PHF1 (endometrial); CDKN2A and MCM2 were markers of the cervical acceptance test, so their rank is partly expected by design. In 1,022 cells of the consensus heatmap (171 distinct gene symbols), a unit’s deposited result file listed the gene under another symbol, and the value was recovered only through the harmonised gene names.

**Fig. 2.**
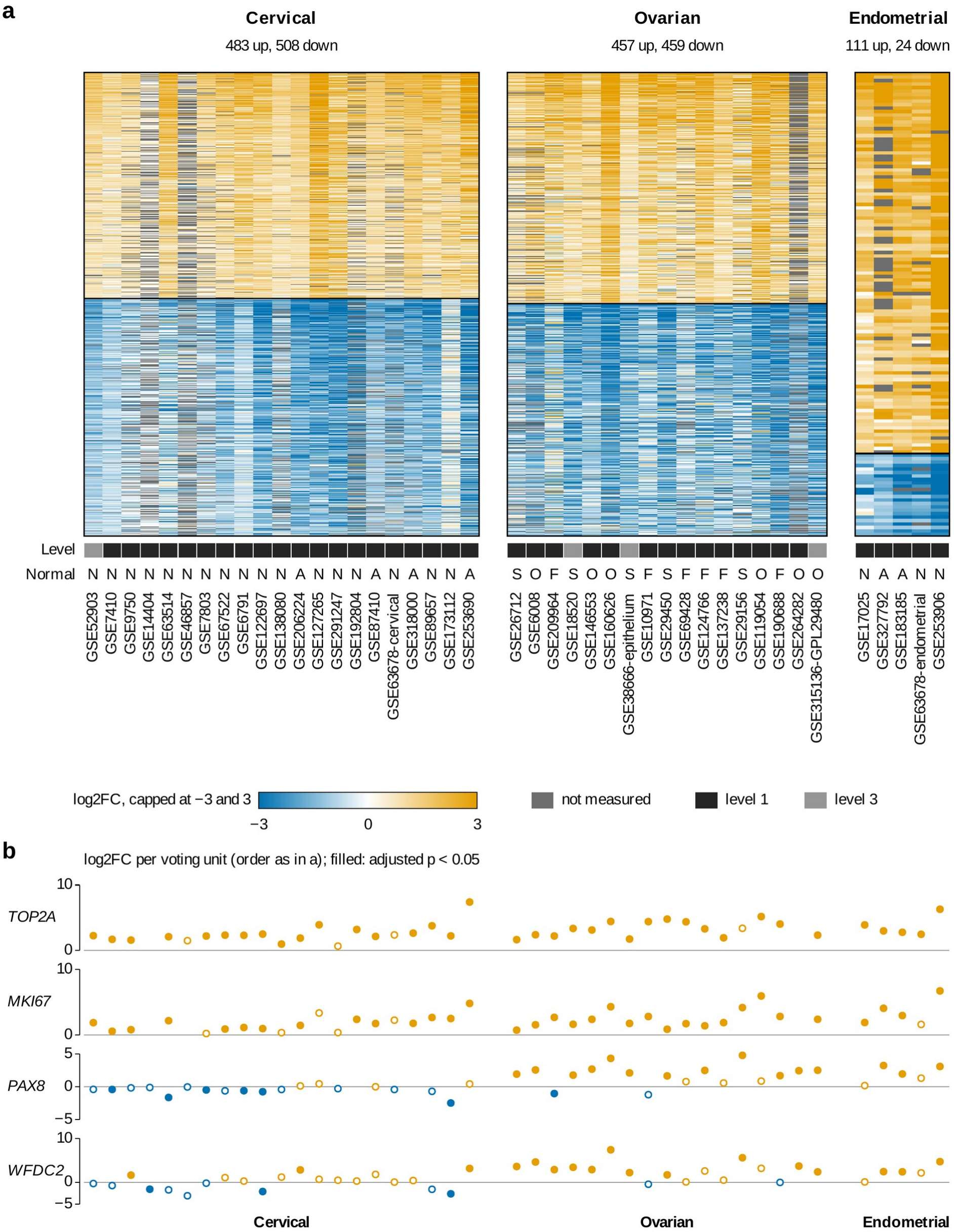
Consensus genes and marker genes in the voting units. a, log2FC (log2 fold change, tumour against normal) of every strict consensus gene (rows; up genes, then down genes, each in rank order of the robust rank aggregation) in every voting unit (columns, in the order of Fig. 1c), as given in the consensus gene tables of the main run (Supplementary Tables S6 to S8), whose values come from the units’ gene lists joined by gene name. Genes: Cervical up 483, Cervical down 508, Ovarian up 457, Ovarian down 459, Endometrial up 111, Endometrial down 24. Voting units: Cervical 21, Ovarian 17, Endometrial 5. Colour: orange, higher in tumour; blue, lower; white, 0; scale capped at -3 and 3 (3,828 of 37,058 cells lie beyond the cap and take the colour of the cap); dark grey, gene not measured in the unit (3,130 cells). Annotation below the columns: level of the unit (dark, level 1; grey, level 3); kind of normal tissue (N, cervix or endometrium, adjacency not stated; A, stated as adjacent to the tumour; F, fallopian tube; O, ovary; S, ovarian surface epithelium); unit (GEO platforms in Supplementary Table S1). Gene numbers are given above each block. In 1,022 cells (211 rows; 171 distinct gene symbols), the unit’s deposited differential-expression result file has no row under the gene symbol of the table, because the file lists the gene under another symbol (for example, CASC5 for KNL1 in GSE52903); every such cell has the value of a row of that file. b, log2FC of 4 marker genes (TOP2A, MKI67, PAX8 and WFDC2) in each voting unit (order as in a), from the units’ deposited differential-expression result files; orange, higher in tumour; blue, lower; filled, adjusted p < 0.05; open, adjusted p >= 0.05; no dot, gene not measured. Units with adjusted p < 0.05: TOP2A, Cervical 17 up and 0 down of the 20 units that measure it (of 21 voting units), Ovarian 15 up and 0 down of the 16 units that measure it (of 17 voting units), Endometrial 5 up and 0 down of the 5 units that measure it (of 5 voting units); MKI67, Cervical 14 up and 0 down of the 19 units that measure it (of 21 voting units), Ovarian 16 up and 0 down of the 16 units that measure it (of 17 voting units), Endometrial 4 up and 0 down of the 5 units that measure it (of 5 voting units); PAX8, Cervical 0 up and 6 down of the 19 units that measure it (of 21 voting units), Ovarian 12 up and 1 down of the 17 units that measure it (of 17 voting units), Endometrial 3 up and 0 down of the 5 units that measure it (of 5 voting units); WFDC2, Cervical 3 up and 3 down of the 21 units that measure it (of 21 voting units), Ovarian 11 up and 0 down of the 17 units that measure it (of 17 voting units), Endometrial 3 up and 0 down of the 5 units that measure it (of 5 voting units)

The four lists of each cancer and direction (strict and inclusive mode, each with and without level 2) shared 235 of 483 cervical up and 144 of 508 cervical down genes, 124 of 457 ovarian up and 68 of 459 ovarian down genes, and 9 of 111 endometrial up genes; the inclusive endometrial down lists were empty (Fig. 3a). The inclusive lists of the main run were smaller than the strict lists (236 up and 146 down cervical genes, 127 and 70 ovarian genes, and 16 and 0 endometrial genes). With the level-2 units added, the strict lists held 748 and 789 cervical genes, 608 and 614 ovarian genes, and 106 and 13 endometrial genes. The unsigned cross-check of the main run gave 828 cervical, 831 ovarian and 94 endometrial genes (Supplementary Table S5). Four marker genes are shown unit by unit in Fig. 2b. TOP2A was significantly higher in 17 of 20, 15 of 16 and 5 of 5 cervical, ovarian and endometrial units that measured it, and lower in none, and MKI67 in 14 of 19, 16 of 16 and 4 of 5. PAX8 was significantly lower in 6 of 19 cervical units and higher in 12 of 17 ovarian units, and WFDC2 was higher in 11 of 17 ovarian units. TOP2A, PAX8 and WFDC2 were acceptance markers for the ovarian units, and TOP2A and MKI67 for the endometrial units, so their agreement in those units is expected by design; only their behaviour in the cervical units is independent of the tests.

**Fig. 3.**
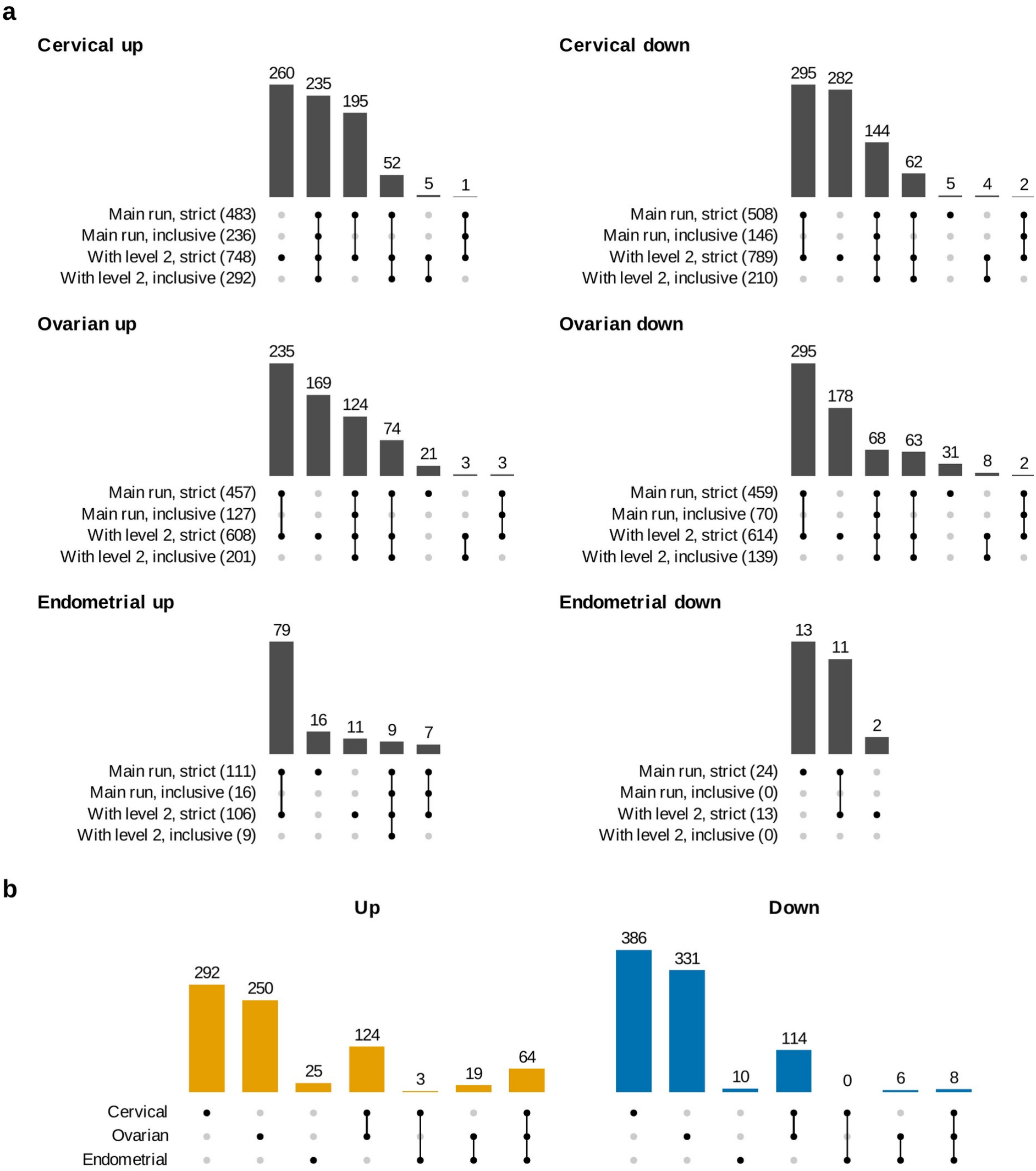
Overlap of the consensus lists between runs and between cancers. a, Overlaps among four consensus lists of each cancer and direction: the main run (levels 1 and 3) and the run with level 2 (levels 1, 2 and 3), each in strict mode (each unit contributes its genes at adjusted p < 0.05, and only with at least 25 such genes) and in inclusive mode (each unit contributes its first 500 genes by p); a gene is in a list at Benjamini-Hochberg adjusted p < 0.05. Bars, genes in exactly the lists marked by black dots below them; numbers after the list names, list sizes. Cervical up: Main run, strict 483, Main run, inclusive 236, With level 2, strict 748, With level 2, inclusive 292; 235 in all four lists. Cervical down: Main run, strict 508, Main run, inclusive 146, With level 2, strict 789, With level 2, inclusive 210; 144 in all four lists. Ovarian up: Main run, strict 457, Main run, inclusive 127, With level 2, strict 608, With level 2, inclusive 201; 124 in all four lists. Ovarian down: Main run, strict 459, Main run, inclusive 70, With level 2, strict 614, With level 2, inclusive 139; 68 in all four lists. Endometrial up: Main run, strict 111, Main run, inclusive 16, With level 2, strict 106, With level 2, inclusive 9; 9 in all four lists. Endometrial down: Main run, strict 24, Main run, inclusive 0, With level 2, strict 13, With level 2, inclusive 0; 0 in all four lists. The 5 endometrial leave-one-source-out runs are shown in Supplementary Fig. S5. b, Strict consensus genes found in exactly the named cancers (orange, up genes; blue, down genes). Up: cervical 292, ovarian 250, endometrial 25, cervical + ovarian 124, cervical + endometrial 3, ovarian + endometrial 19, cervical + ovarian + endometrial 64; Down: cervical 386, ovarian 331, endometrial 10, cervical + ovarian 114, cervical + endometrial 0, ovarian + endometrial 6, cervical + ovarian + endometrial 8

Across the three cancers, 64 up genes and 8 down genes were in the consensus of all three (Fig. 3b). The 64 shared up genes were mainly cell-division genes, among them CDK1, CCNB1, BUB1, AURKA and FOXM1. The 8 shared down genes were BCHE, GPRASP1, GSTM5, LMOD1, OSR2, PODN, TGFBR3 and TNS2. Six genes went in opposite directions, all lower in cervical and higher in ovarian cancer: CRABP2, KLK6, KLK7, KLK8, MAL and PRSS2; MAL was a marker of the cervical acceptance test, so its direction in cervical cancer is partly expected by design. No endometrial consensus gene was opposite to either other cancer. Most cervical and ovarian consensus genes were found in that cancer only (292 cervical and 250 ovarian up genes, and 386 and 331 down genes), whereas most endometrial genes were shared with another cancer (25 of 111 up genes and 10 of 24 down genes were endometrial only).

### Robustness of the consensus

Down lists were less robust than up lists to the choice of the gene universe. The genes kept under all five choices of N were 328 of 483 cervical up and 159 of 508 cervical down genes, 237 of 457 ovarian up and 160 of 459 ovarian down genes, and all 111 endometrial up but 12 of 24 endometrial down genes (Supplementary Tables S9 and S10). Every gene missing from this robust core was lost when each list was scored against the genes of its own input file; some were also lost under other choices. Of the 8 down genes shared by the three cancers, only BCHE and GSTM5 were in the robust core of all three. The size of each list also changed with N: when every gene measured in any voting unit was used, the lists held 1,535 up and 1,092 down cervical genes, 1,064 and 1,501 ovarian genes, and 692 and 529 endometrial genes, each containing all main-run genes.

The sensitivity runs kept between 0.458 and 1.000 of the main-run genes (Supplementary Fig. S3). The lowest shares were those of the endometrial lists with level 2 (11 of 24 down and 95 of 111 up genes) and of the ovarian runs that merge the units sharing normal samples into one source (335 of 459 down and 390 of 457 up genes; with level 2, 350 of 459 and 414 of 457); every other cervical and ovarian run kept at least 0.92.

In ovarian cancer, the down genes differed strongly with the kind of normal tissue (Supplementary Fig. S4). The run with fallopian-tube normals only (6 units) gave 156 up genes but only 44 down genes, of which 146 and 36 were main-run genes; the run with ovary or surface-epithelium normals only (11 units) gave 284 up and 297 down genes, of which 252 and 272 were main-run genes. The two restricted runs shared 98 up genes but only 11 down genes. The two runs differ in the number of units as well as in the kind of normal tissue, so the difference cannot be put down to the tissue alone. One fallopian-tube unit, GSE209964, had the largest share of ovarian consensus down genes with the opposite sign (123 of the 453 it measured, 54 of them significant; the median over units and directions was 0.07). Of the ovarian consensus genes, 203 up and 174 down genes were also significant in both a fallopian-tube unit (GSE137238) and a normal-ovary unit (GSE6008).

When every pair of ovarian voting units was left out, the median share of main-run genes found again was 0.816 for the up list (range 0.663 to 0.974) and 0.763 for the down list (range 0.481 to 0.967) (Supplementary Fig. S5a). The lowest shares came from pairs that include one unit, GSE160626 (18 tumours and 7 normal ovaries): the 16 pairs with this unit kept 0.663 to 0.851 of the up genes and 0.481 to 0.793 of the down genes, against 0.716 to 0.974 and 0.621 to 0.967 for the 120 pairs without it, and the ten lowest down shares were all pairs with this unit. The lowest up share (0.663) was that of the pair GSE160626 and GSE18520.

The endometrial result depended strongly on single datasets (Supplementary Fig. S5b, c). When each of the five sources was left out in turn, 31 to 81 of the 111 up genes and 0 to 13 of the 24 down genes were kept; without GSE183185, only 31 up genes and no down gene remained. Twenty-six up genes were kept in every run, and 25 of them were among the 64 up genes shared by all three cancers; the exception was HK2. No down gene was kept in every run, although 14 of the 24 down genes, and 46 of the 111 up genes, were significant in the same direction in all five sources. The sources agreed only moderately: the Spearman correlation of log2 fold changes was 0.55 to 0.81 for the six pairs of sources without GSE17025, but 0.25 to 0.43 for the four pairs that include it. The sources also differed in size of result: GSE183185 had 10,748 genes at an adjusted p-value below 0.05, three other sources 4,924 to 5,439, and the endometrial part of GSE63678 had 710 (Supplementary Table S4); without the last of these, the down list grew to 31 genes, 13 of them main-run genes. One RNA-sequencing source, GSE327792, did not measure 34 of the 111 up genes, among them AURKA, BIRC5, CCNB1, CDC20, FOXM1 and TPX2, which its low-count filter removed; these genes counted as not significant in that source, so they cannot be among the genes significant in all five sources. Thirty of these 34 genes were significant in the same direction in all four other sources, so the count of 46 understates the agreement between sources; 9 of the 26 up genes kept in every run are among the 34.

### External validation

All eight pre-set verdict tests were met (Fig. 4a; Table 1; Supplementary Table S20). Direction agreement (M1) ranged from 0.835 to 1.000, significant agreement (M2) from 0.793 to 1, and the random-set p-value (M3) was 1/10,001 for six of the eight tests. The cervical down list had the lowest direction agreement (0.835; Wilson interval 0.800 to 0.864), close to the pre-set 0.80. The endometrial down list passed narrowly against GTEx uterus, with a random-set p-value of 0.0046 against the threshold of 0.00625 (0.0031 against TCGA endometrial normals); a separate check with fold changes shrunk with a normal prior, run in a second computing environment, gave 0.0066, and the contrast in endometrioid tumours only gave 0.0070, both above the threshold. In every contrast the list genes changed far more than the other genes of the universe; for example, the median log2 fold change of the cervical up genes was 2.43, against 0.39 for the other genes (Fig. 4b).

**Fig. 4.**
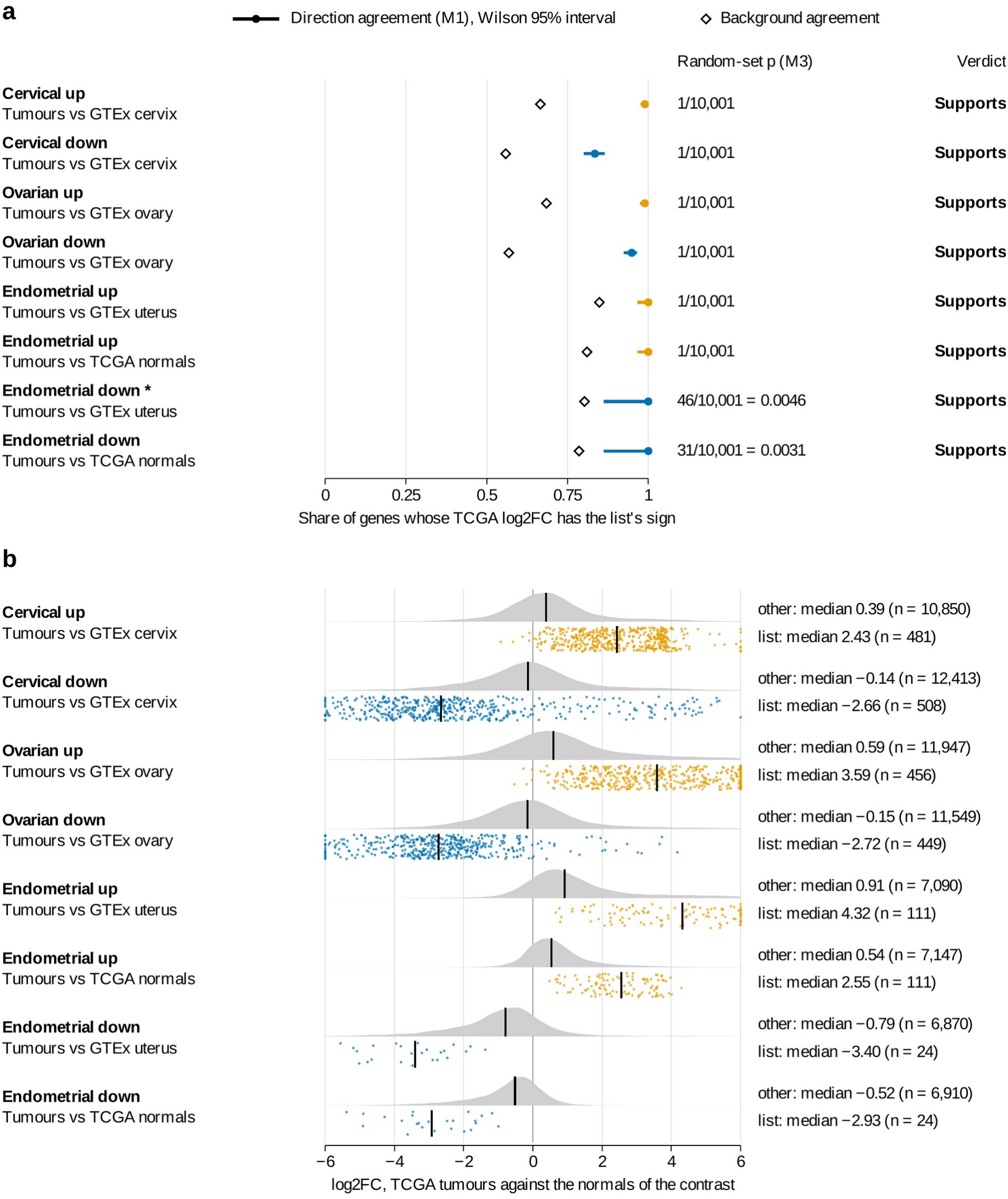
External validation of the consensus lists in TCGA tumours against GTEx and TCGA normals. a, The 8 rows with a verdict test. Direction agreement (M1): share of measured list genes with the list’s sign; dot (orange, up list; blue, down list) with its 95% Wilson interval (line). Background agreement (open diamond): the same share among all genes of the contrast’s universe, which includes the list’s genes. Random-set p (M3): (k + 1) / 10,001, where k is the number of the 10,000 random gene sets, each of the list’s size and drawn from the universe, with at least as many genes of the list’s sign. Verdict "Supports": M1 >= 0.80 and M3 p < 0.05 / m, with m = 8 tests (threshold 0.00625). Cervical up, TCGA cervical tumours vs GTEx cervix: 481 of 483 measured, 304 tumours, 14 normals; Direction agreement (M1) 0.990 (95% Wilson interval 0.976 to 0.996); Background agreement 0.666; Random-set p (M3) 1/10,001; Supports. Cervical down, TCGA cervical tumours vs GTEx cervix: 508 of 508 measured, 304 tumours, 14 normals; Direction agreement (M1) 0.835 (95% Wilson interval 0.800 to 0.864); Background agreement 0.559; Random-set p (M3) 1/10,001; Supports. Ovarian up, TCGA ovarian tumours vs GTEx ovary: 456 of 457 measured, 422 tumours, 180 normals; Direction agreement (M1) 0.989 (95% Wilson interval 0.975 to 0.995); Background agreement 0.685; Random-set p (M3) 1/10,001; Supports. Ovarian down, TCGA ovarian tumours vs GTEx ovary: 449 of 459 measured, 422 tumours, 180 normals; Direction agreement (M1) 0.949 (95% Wilson interval 0.924 to 0.966); Background agreement 0.568; Random-set p (M3) 1/10,001; Supports. Endometrial up, TCGA endometrial tumours vs GTEx uterus: 111 of 111 measured, 541 tumours, 142 normals; Direction agreement (M1) 1.000 (95% Wilson interval 0.967 to 1.000); Background agreement 0.848; Random-set p (M3) 1/10,001; Supports. Endometrial up, TCGA endometrial tumours vs TCGA endometrial normals: 111 of 111 measured, 541 tumours, 35 normals; Direction agreement (M1) 1.000 (95% Wilson interval 0.967 to 1.000); Background agreement 0.810; Random-set p (M3) 1/10,001; Supports. Endometrial down, TCGA endometrial tumours vs GTEx uterus: 24 of 24 measured, 541 tumours, 142 normals; Direction agreement (M1) 1.000 (95% Wilson interval 0.862 to 1.000); Background agreement 0.803; Random-set p (M3) 46/10,001 = 0.0045995; Supports. Endometrial down, TCGA endometrial tumours vs TCGA endometrial normals: 24 of 24 measured, 541 tumours, 35 normals; Direction agreement (M1) 1.000 (95% Wilson interval 0.862 to 1.000); Background agreement 0.786; Random-set p (M3) 31/10,001 = 0.0030997; Supports. * Endometrial down, TCGA endometrial tumours vs GTEx uterus: random-set p (M3) 0.0045995 is below the threshold 0.00625, but the verdict depends on how fold changes are estimated: a check with fold changes shrunk with a normal prior gave 0.0065993, and the contrast restricted to endometrioid tumours gives 0.0069993 (Supplementary Fig. S6); both are above the threshold. In the panel, each row is labelled with its list and, in short form, its contrast ("Tumours" stands for the TCGA tumours of the list’s cancer); the numbers of measured genes, tumours and normals are given in Table 1. b, log2FC of the measured list genes (dots; orange, up list; blue, down list) against the other genes of the universe (grey density, computed on all values and drawn between - 6 and 6); list genes beyond the axis are drawn at its edge; short black lines, medians of the list genes and of the other genes. Cervical up, TCGA cervical tumours vs GTEx cervix: median 2.43 for the 481 list genes and 0.39 for the 10,850 other genes; beyond the axis, 8 list and 61 other genes; Cervical down, TCGA cervical tumours vs GTEx cervix: median -2.66 for the 508 list genes and -0.14 for the 12,413 other genes; beyond the axis, 14 list and 94 other genes; Ovarian up, TCGA ovarian tumours vs GTEx ovary: median 3.59 for the 456 list genes and 0.59 for the 11,947 other genes; beyond the axis, 73 list and 280 other genes; Ovarian down, TCGA ovarian tumours vs GTEx ovary: median - 2.72 for the 449 list genes and -0.15 for the 11,549 other genes; beyond the axis, 18 list and 93 other genes; Endometrial up, TCGA endometrial tumours vs GTEx uterus: median 4.32 for the 111 list genes and 0.91 for the 7,090 other genes; beyond the axis, 18 list and 248 other genes; Endometrial up, TCGA endometrial tumours vs TCGA endometrial normals: median 2.55 for the 111 list genes and 0.54 for the 7,147 other genes; beyond the axis, 0 list and 9 other genes; Endometrial down, TCGA endometrial tumours vs GTEx uterus: median -3.40 for the 24 list genes and -0.79 for the 6,870 other genes; beyond the axis, 0 list and 22 other genes; Endometrial down, TCGA endometrial tumours vs TCGA endometrial normals: median -2.93 for the 24 list genes and -0.52 for the 6,910 other genes; beyond the axis, 0 list and 6 other genes. The rows without a verdict test (descriptive, sensitivity and secondary) are shown in Supplementary Fig. S6

Two features of the validation limit what it shows. First, most genes of each universe already had the list’s sign: the background agreement was 0.559 to 0.848 in the verdict contrasts, and the random-set test measures each list against this background. Second, the signature score (M4) did not separate the lists from random gene sets, because random sets also separated tumour from normal tissue almost perfectly (over all contrasts, area under the curve 0.998 to 1 and signature-score p-values 0.0999 to 0.978; Supplementary Table S20). The rows without a verdict test gave direction agreement of 0.839 to 1.000 (Supplementary Fig. S6); the cervical contrast against TCGA’s own normals rests on three normal samples, and its down list had the lowest significant agreement of any row (0.655). All 26 endometrial up genes kept in every leave-out run had the up sign in every contrast (random-set p-values 0.0044 to 0.0141, not judged). The second analysis by separate code agreed with the primary analysis within the tolerance fixed before it was run: the Spearman correlation of log2 fold changes was 0.9488 to 0.9837, and among genes significant in both analyses 0.99021 to 1 had the same sign, in the four judged contrasts.

### Pathways and networks

Cell-cycle terms led the g:Profiler results of all three up lists (Fig. 5a). The second route confirmed 783 of 871 testable terms for the cervical up list, 484 of 555 for the ovarian up list and 198 of 198 for the endometrial up list, and 430 of 527 and 239 of 323 terms for the cervical and ovarian down lists (Supplementary Tables S16 and S17). The leading terms of the down lists were broad, and most of them could not be tested by the second route. The single term of the endometrial down list (Polycomb repressive complex, KEGG) could not be tested and is not reported as a pathway finding.

**Fig. 5.**
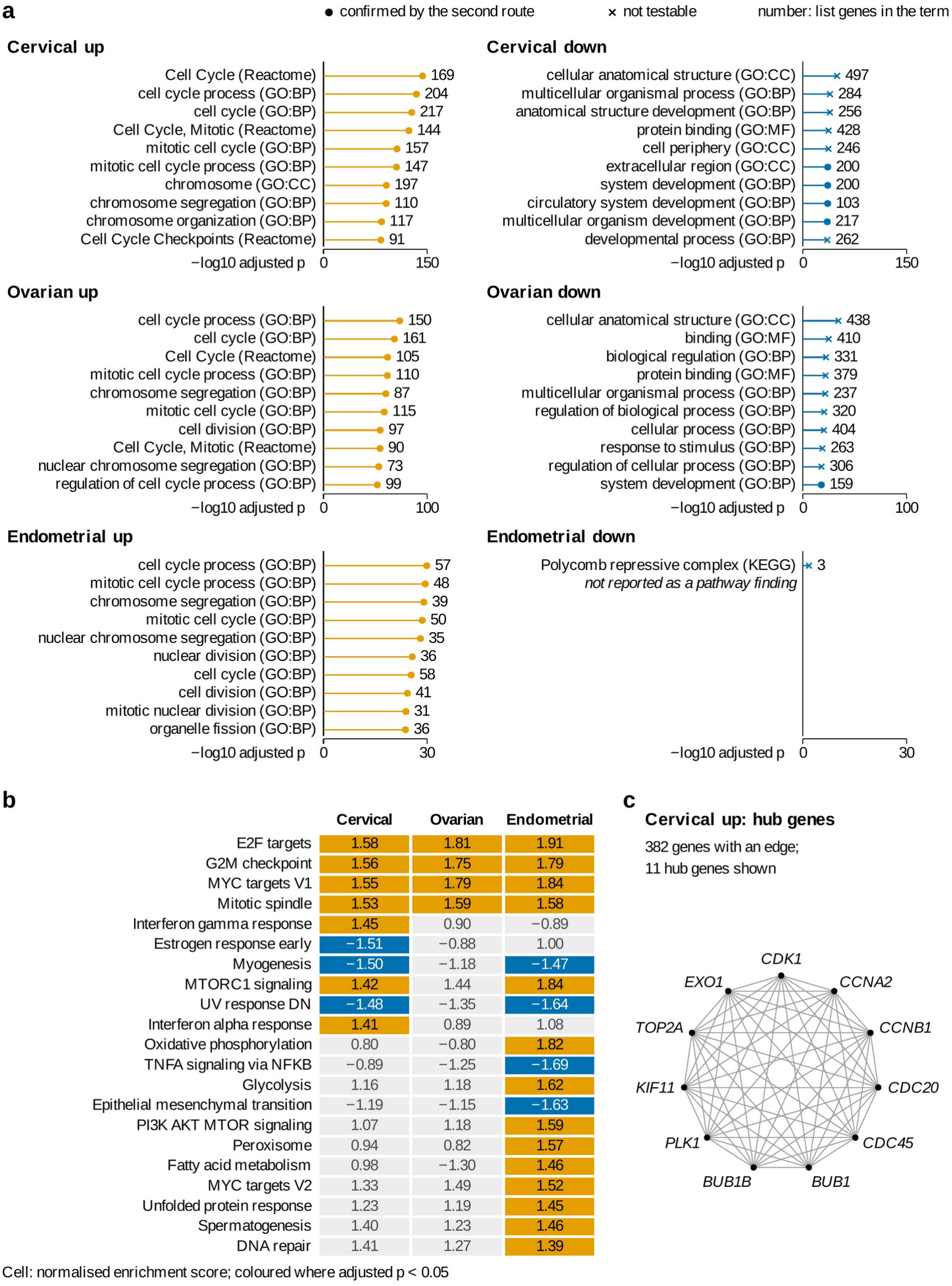
Pathways of the consensus genes. a, g:Profiler terms (version e114_eg62_p19; g:SCS-adjusted p; sources GO:BP, GO:MF, GO:CC, KEGG, Reactome and WikiPathways) of the main up and down sets: the 10 terms with the smallest adjusted p of each set, or all terms of a set that has fewer (ties ordered by source, then term ID), in order of adjusted p (terms shown: Cervical 10 up and 10 down, Ovarian 10 up and 10 down, Endometrial 10 up and 1 down). Line length, -log10 adjusted p (scale per cancer; orange, up set; blue, down set); number at the end of the line, genes of the set in the term; mark at the end of the line: filled circle, confirmed by an independent route (msigdbr 26.1.1 pathways and org.Hs.eg.db Gene Ontology terms, each of 2 to 5,000 genes; Benjamini-Hochberg adjusted p < 0.05); open circle, not confirmed; cross, term not testable in that route (35 confirmed, 16 not testable, 0 not confirmed). The Endometrial down set has a single term (Polycomb repressive complex, KEGG), which cannot be tested by the independent route; it is therefore not reported as a pathway finding. b, MSigDB Hallmark gene sets (msigdbr 26.1.1, 50 sets in the collection) tested by pre-ranked gene-set enrichment analysis (fgsea; sets of 10 to 500 genes; 10,000 initial permutations; random seed 42), shown when adjusted p < 0.05 in at least one cancer (21 sets; Cervical 10, Ovarian 4, Endometrial 18). Ranked genes: per cancer, the genes of the main run’s unsigned robust rank aggregation (RRA), that is, the genes at adjusted p < 0.05 in at least one voting unit, ranked by the sign of their median log2FC times -log10 of their RRA score. Genes whose RRA score is 1 (its cap) have a ranking value of 0: 23,474 of 26,718 (87.9%, cervical); 23,086 of 27,485 (84.0%, ovarian); 10,428 of 14,277 (73.0%, endometrial). This rank-based test draws on the same consensus evidence as g:Profiler and complements it; it is not independent confirmation. Cell, normalised enrichment score (NES); coloured where adjusted p < 0.05 (orange, NES > 0; blue, NES < 0); grey, adjusted p >= 0.05. Set names are shown without the prefix HALLMARK; the adjusted p-values are given in Supplementary Table S19. c, Cervical up network (STRING v12, confidence >= 0.700): 382 genes with an edge and 5,478 edges; 11 hub genes, with 55 edges among them. The hub genes are drawn on a circle with the edges among them (grey lines); clockwise from the top in order of degree (number of edges) in the whole network: CDK1 150, CCNA2 129, CCNB1 127, CDC20 122, CDC45 119, BUB1 118, BUB1B 114, PLK1 113, KIF11 109, TOP2A 107, EXO1 107. Hub rule: a hub gene is in the top 10 of at least 3 of the 6 methods (cytoHubba-type scores: degree; maximum neighbourhood component, MNC; density of MNC, DMNC; maximal clique centrality, MCC; closeness; betweenness); a gene is in a method’s top 10 when its rank is 10 or better, and tied genes share the smallest rank number, so a top 10 can hold more than 10 genes. The networks of the other lists are shown in Supplementary Fig. S7

Among the Hallmark gene sets, E2F targets, G2M checkpoint, MYC targets V1 and mitotic spindle were higher in all three cancers (Fig. 5b; Supplementary Tables S18 and S19). In ovarian cancer no other Hallmark set was significant. In cervical cancer, six further sets (interferon alpha and gamma response and mTORC1 signalling higher; early oestrogen response, myogenesis and the UV-response-down set lower) were borderline, with adjusted p-values of 0.041 to 0.047. In endometrial cancer, 18 sets were significant, among them mTORC1 signalling, oxidative phosphorylation and glycolysis higher, and TNF-alpha signalling via NF-kB and epithelial-mesenchymal transition lower, each with an adjusted p-value of 0.0006 or below. Between 73.0% and 87.9% of the ranked genes had a ranking value of 0, so these results draw on the same evidence as the consensus lists (Fig. 5b). Among the KEGG and Gene Ontology sets, treated as supporting evidence only, 1 and 34 were significant in cervical cancer, 0 and 28 in ovarian cancer, and 6 and 102 in endometrial cancer; four of the endometrial sets (one KEGG and three Gene Ontology sets) rest on a single gene with a non-zero ranking value and are flagged in Supplementary Table S19.

The five larger main consensus lists formed far more STRING edges than expected: 5,478 against 784 expected for the cervical up list, 364 against 109 for the cervical down list, 3,818 against 463 for the ovarian up list, 226 against 94 for the ovarian down list and 1,184 against 67 for the endometrial up list (Supplementary Table S14). The up networks had 11 (cervical), 12 (ovarian) and 10 (endometrial) hub genes and shared seven of them: BUB1, BUB1B, CCNB1, CDC20, CDK1, KIF11 and TOP2A (Fig. 5c; Supplementary Fig. S7; Supplementary Table S15). The ten cervical down hubs were ESR1, FOS and vascular, stromal and growth-factor genes (KDR, TEK, CD34, CXCL12, IGF1, FGF2, CCN2 and DCN). The 13 ovarian down hubs were seven metabolic enzymes (ALDH1A1, ALDH1A3, ADH1B, ADH1C, MAOA, MAOB and AOX1) together with BCL2, FOXO1, KIT, CAV1, AKT3 and IRS1; ten of the 13 (all but FOXO1, ADH1C and ALDH1A3) were also significantly lower in both the fallopian-tube unit and the normal-ovary unit named above. The two cancers shared no down hub. The endometrial down list formed only 3 edges among 5 genes (CBX7, PHF1, STAT5B, EZH1 and ABL1), so all five are hub genes by construction and are not presented as a hub finding; of the five, CBX7, PHF1 and STAT5B are robust to the choice of the gene universe, and EZH1 and ABL1 are not. In the wider sensitivity set of endometrial down genes (450 genes), which formed 309 edges against 90 expected, the 12 hub genes were mostly smooth-muscle genes, among them MYH11, ACTA2, CNN1, TAGLN, MYLK and ACTG2 (Supplementary Table S14).

## Discussion

This re-analysis set out what the public tumour-against-normal expression data for three gynaecological cancers can answer, where they agree, and how far their agreement holds. Three results stand out. First, only about a third of the dataset units could answer the question, and for endometrial cancer the public record is dominated by treatment experiments, leaving five voting units. Second, the agreement is strong and reproducible for the up genes of cervical and ovarian cancer, but weaker for the down genes, which depend more on the gene universe and, in ovarian cancer, on the kind of normal tissue. Third, the endometrial consensus rests on few sources and changes markedly when any one of them is left out.

The census shows that the number of deposited series overstates the evidence available for a tumour-against-normal question. No unit was discarded for being small: units with fewer than three samples on one side were analysed and used in a sensitivity run, and units were left out of the analysis only where they asked a different question, could not be analysed by any method or, in one case, failed a check of the fold changes, while units repeating the patients of another unit were shown without a separate vote. Duplicated expression profiles in public databases have been described before, together with their effect on combined analyses [8]; here, 17 units in 5 sources held the same patients, and each source was given one vote. Histotype was not recorded in the public records of a substantial share of voting units, which limits any histotype-specific claim from these data.

In ovarian cancer the down genes differed with the kind of normal tissue far more than the up genes. In ovarian cancer, high-grade serous carcinoma is thought to arise mostly in the fallopian tube [41], fallopian-tube and ovarian surface epithelium differ in their expression profiles [42, 43], and some genes that are high in cancer relative to surface epithelium are equally high in fallopian-tube epithelium [43]. Normal tissue adjacent to a tumour also differs from healthy tissue [9]. The present results give a measure of this for a multi-dataset consensus: the units with fallopian-tube normals agreed on 156 up genes but on only 44 down genes, and only 11 down genes were shared with the run on ovary or surface-epithelium normals, against 98 up genes; the smaller number of fallopian-tube units may account for part of this difference. A down list therefore describes the normal tissue against which it was derived as much as the tumour, and the kind of normal tissue should be reported with any such list. The lower robustness of down lists to the gene universe points the same way.

The endometrial results show how far a consensus from few sources can be trusted. Fourteen of the 24 endometrial down genes were significant in the same direction in all five sources, yet none was kept in all five leave-one-source-out runs, and without one source, GSE183185, no down gene remained. One RNA-sequencing source did not measure 34 of the 111 up genes because of its low-count filter. The 26 up genes kept in every leave-out run were, with one exception, among the up genes shared by all three cancers; the exception, HK2, is a glycolysis gene, in keeping with the higher glycolysis gene set in endometrial cancer, but a single gene does not establish a cancer-specific programme. Instability of gene lists derived from different datasets is a known problem [10]; these results put a measure on it for the public endometrial data.

Much of the shared signal confirms known biology and serves as an anchor for the method rather than a discovery. The cell-division genes and hub genes shared by the three cancers reflect tumour proliferation, which is a common feature of the gynaecological cancers in TCGA [5]. Several of the genes going in opposite directions in cervical and ovarian cancer are known in each cancer: MAL is silenced in cervical cancer [44], and kallikreins, among them KLK6, KLK7 and KLK8, are overexpressed in ovarian cancer [45]. Among the eight genes lower in all three cancers, loss of TGFBR3 has been reported in ovarian [46], endometrial [47] and cervical [48] cancer; lower values of such genes may, however, reflect the composition of the normal samples rather than a change in tumour cells, as the smooth-muscle hub genes of the wider endometrial down set suggest. Similarly, ALDH1A1, an ovarian down hub gene, is lost early in high-grade serous carcinoma [49]; it was lower against both fallopian-tube and normal-ovary tissue in the two units examined, although the ovarian down list as a whole is the list most dependent on the kind of normal tissue.

The external validation shows that the direction of the consensus genes holds in independent tumour and normal tissue, but its strength should not be overstated. In the GTEx contrasts, tumours and normals come from different projects, so part of every difference may come from the projects rather than from cancer [50]; most genes of each universe already had the list’s sign; and the signature score could not separate the lists from random gene sets. The random-set test was chosen in advance for this reason, as it measures each list against that background. GTEx ovary and uterus are whole-tissue samples, which differ from several of the normal tissues of the cohort, such as ovarian surface epithelium, fallopian tube and endometrium. The validation therefore supports the direction of the consensus genes, not their specificity, a clinical use or the cell type in which they change.

Many single-pipeline analyses of public data have been published for each of these cancers. The present work complements them by accounting for every dataset found, recording the reason for each decision, fixing the rules in a dated record, with the decisions made after data had been seen marked as such, and testing the result in independent tissue. The complete record, including the code, sample maps, per-unit results and the dated decision record, is deposited openly so that each step can be checked and repeated [51].

## Limitations

- The cohort is small for each cancer: 21 cervical, 17 ovarian and 5 endometrial voting units, with a median of 10, 10 and 28 tumours and 6, 7 and 12 normals per unit; the endometrial result in particular rests on five sources.
- Only GEO was searched for the cohort; other repositories, such as ArrayExpress, were not searched.
- Histotypes were pooled within each unit, and the histotype was not recorded in the public records of 14 of the 43 voting units.
- Some level decisions were informed by the analysis itself (for example, the presence of a significant gene or the outcome of an acceptance test), and the acceptance tests were not fully blind to the data. The decision not to judge PAX8 and WFDC2 in ovarian units with fallopian-tube normals was made after results had been seen; three voting units of the main run rest on it. The repeated query dates of STRING and g:Profiler are a further recorded deviation from the protocol, as is the origin of the sample-screen rule, which was chosen after the first endometrial data had been seen.
- The validation compares tumours and normals from different projects in the GTEx contrasts, so no batch correction is possible; TCGA has only three cervical normals; the ovarian contrast against GTEx fallopian tube was not made because fewer than ten donors were available; and the endometrial down verdict depends on the method used to estimate fold changes.
- The robust multi-array average values of four CEL-file units, none of which votes in the main run, could not be reproduced independently; one of them votes in level-2 and sensitivity runs.
- The results of the online services (STRING and g:Profiler) and the permutation statistics of the gene set enrichment analysis could not be recomputed offline; some gene set calls near the 0.05 threshold could change with different permutations.
- Some statistical choices are stated as limits: in two paired designs, a patient keeps one sample after the screen but still counts; one unit was normalised twice; in one two-colour unit, dye is confounded with group; the value scale of two cervical units (GSE166466 and GSE218460) is not established, although no reading of it gives a gene at an adjusted p-value below 0.05; gene names that the harmonisation rule could not assign to one gene (for example HBD, MUM1 and MGC24103) were left unmapped; Ensembl rows covering several genes were removed in the units of the second round but not in the units frozen from the first; the names of units named from Entrez identifiers depend on org.Hs.eg.db 3.22.0; and in GSE253906 the deposited names give TIPARP-AS1 as LINC00886, and the row named ALOX12-AS1 holds MIR497HG.
- The analysis identifies genes that differ between tumour and normal tissue in the public data; it does not show cause, a clinical use or the cell type in which a gene changes.

## Conclusions

Public gene expression data support tumour-against-normal gene lists for cervical and ovarian cancer whose direction holds in independent tissue and whose up genes are the more reproducible part, but only a thin, dataset-dependent list for endometrial cancer. Down genes are more fragile than up genes, and in ovarian cancer they differ strongly with the kind of normal tissue. Studies that combine public data for these cancers should account for every dataset, give each patient source one vote, report the kind of normal tissue and test how far their result depends on single datasets.

## Supporting information

Online Resource 1

Online Resource 2

## Declarations

### Funding

This work was supported by Dr. D. Y. Patil Seed Money Grant 25-26.

### Competing interests

The authors declare no competing interests.

### Ethics approval

Not applicable. This study used only publicly available, de-identified data from the Gene Expression Omnibus, The Cancer Genome Atlas and the Genotype-Tissue Expression project, and did not involve human participants, human tissues or animals; ethics committee approval was therefore not required.

### Consent to participate

Not applicable. No human participants were recruited; only publicly available, de-identified data were analysed, so informed consent to participate was not required.

### Consent for publication

Not applicable.

### Data availability

All data analysed in this study are publicly available. Gene Expression Omnibus (GEO): the 116 series assessed are GSE527, GSE2109, GSE4122, GSE4482, GSE6008, GSE6791, GSE7410, GSE7803, GSE9750, GSE10971, GSE14001, GSE14404, GSE14407, GSE15578, GSE16572, GSE17025, GSE17308, GSE18195, GSE18520, GSE19352, GSE25332, GSE26342, GSE26712, GSE27333, GSE27651, GSE29156, GSE29216, GSE29245, GSE29435, GSE29437, GSE29450, GSE29570, GSE36389, GSE36668, GSE38666, GSE39001, GSE39099, GSE40595, GSE42764, GSE43701, GSE46857, GSE52037, GSE52903, GSE54388, GSE55940, GSE56087, GSE58842, GSE63514, GSE63678, GSE64217, GSE66957, GSE67522, GSE69428, GSE69429, GSE87410, GSE89657, GSE90738, GSE97511, GSE113942, GSE115810, GSE119054, GSE120259, GSE122697, GSE124766, GSE127265, GSE133859, GSE135886, GSE137238, GSE138080, GSE145372, GSE146553, GSE154388, GSE160626, GSE166466, GSE167548, GSE169057, GSE173097, GSE173112, GSE180424, GSE181955, GSE182132, GSE183185, GSE186090, GSE190688, GSE192410, GSE192804, GSE206224, GSE208381, GSE209964, GSE212991, GSE214872, GSE218460, GSE223426, GSE223804, GSE225691, GSE226850, GSE228568, GSE247791, GSE247793, GSE253690, GSE253906, GSE264282, GSE269693, GSE274889, GSE279412, GSE288482, GSE289181, GSE291247, GSE299125, GSE301245, GSE303681, GSE307568, GSE315136, GSE318000, GSE325258, GSE327792. Each series record is reached directly at https://www.ncbi.nlm.nih.gov/geo/query/acc.cgi?acc= followed by its accession (for example, https://www.ncbi.nlm.nih.gov/geo/query/acc.cgi?acc=GSE63514); the dataset units, level and use of every series are given in Supplementary Table S1. External validation: RNA-sequencing gene counts of The Cancer Genome Atlas projects TCGA-CESC (https://portal.gdc.cancer.gov/projects/TCGA-CESC), TCGA-OV (https://portal.gdc.cancer.gov/projects/TCGA-OV) and TCGA-UCEC (https://portal.gdc.cancer.gov/projects/TCGA-UCEC) (dbGaP phs000178) and of the Genotype-Tissue Expression project release v8 tissues cervix uteri, ovary and uterus (dbGaP phs000424.v8.p2, https://www.ncbi.nlm.nih.gov/projects/gap/cgi-bin/study.cgi?study_id=phs000424.v8.p2) were obtained through recount3 version 1.20.0 (recount3 projects CESC, OV, UCEC, CERVIX_UTERI, OVARY and UTERUS; GENCODE v26 gene annotation; https://rna.recount.bio/). Gene annotation: org.Hs.eg.db version 3.22.0 (Entrez Gene source date 24 September 2025, Gene Ontology source date 22 July 2025; https://doi.org/10.18129/B9.bioc.org.Hs.eg.db) and the HGNC complete gene set (hgnc_complete_set.txt) downloaded on 3 November 2026 from https://www.genenames.org/download/statistics-and-files/. Protein interaction networks: STRING version 12.0 (https://version-12-0.string-db.org), Homo sapiens, minimum combined score 0.700, queried on 30 November and 2 December 2026. Functional enrichment: g:Profiler data version e114_eg62_p19_9dc92ac8 (https://biit.cs.ut.ee/gprofiler/gost), with the sources Gene Ontology biological process, molecular function and cellular component, KEGG, Reactome and WikiPathways; the second route used Gene Ontology annotation from org.Hs.eg.db 3.22.0 and the KEGG (legacy) (https://www.gsea-msigdb.org/gsea/msigdb/human/genesets.jsp?collection=CP:KEGG_LEGACY), Reactome (https://www.gsea-msigdb.org/gsea/msigdb/human/genesets.jsp?collection=CP:REACTOME) and WikiPathways (https://www.gsea-msigdb.org/gsea/msigdb/human/genesets.jsp?collection=CP:WIKIPATHWAYS) collections of the Molecular Signatures Database (MSigDB) obtained through msigdbr version 26.1.1; gene set enrichment analysis used the MSigDB Hallmark (https://www.gsea-msigdb.org/gsea/msigdb/human/genesets.jsp?collection=H), KEGG (legacy) and Gene Ontology biological process (https://www.gsea-msigdb.org/gsea/msigdb/human/genesets.jsp?collection=GO:BP) collections through the same msigdbr version. Processed data: the scripts, design files, sample maps, per-unit results, consensus, validation, network and enrichment outputs, result tables, figure source data and the dated decision record are deposited in Zenodo (https://doi.org/10.5281/zenodo.24962710) [51].

### Code availability

All code is deposited in the same Zenodo record.

### Author contributions

Nidhi Aggarwal conceived and designed the study, supervised its critical stages and performed the final analysis. Sanika Misar and Jacob Ebnezer collected the data, reviewed the publications associated with the Gene Expression Omnibus datasets and performed the primary analysis. Hemant Deshpande supervised the study and contributed to the interpretation of the results. All authors read and approved the final manuscript.

### Use of artificial intelligence

NotebookLM (Google) was used to read the Methods and Results sections of the publications linked to the re-analysed Gene Expression Omnibus datasets. Claude (Anthropic) was used to help write and check the analysis code, to check reported numbers against the result files, and to draft and edit the manuscript text. All output was reviewed and verified by the authors, who take full responsibility for the content of the manuscript.

## Supplementary information

Supplementary File 1 (Supplementary_File_1_Figures_S1-S7.pdf) holds Supplementary Figs. S1 to S7 with their captions.

Supplementary File 2 (Supplementary_File_2_Tables_S1-S21.xlsx) holds Supplementary Tables S1 to S21, one sheet per table.

**Supplementary Fig. S1 Samples flagged by the sample quality-control screen** Within each group (tumour or normal) of at least 4 included samples of a unit, a sample is flagged when its median correlation with the other samples of its group is below the group’s median of these values by more than max(4 x MAD, 0.05), where MAD is the median absolute deviation (R’s stats::mad, scaled by 1.4826). Groups of fewer than 4 samples are not screened. The screen is a quality-control check only; every flagged sample was kept in the analysis. Only the 36 units with at least one flagged sample are shown (units of levels 1, 2 and 3), including 1 sample set used in a sensitivity run (GSE10971 with all 13 tumours). Bars, flagged samples per unit and group (dark grey, tumours; light grey, normals); label, flagged / included in the group. 81 flagged entries (GEO samples) in 36 units; 4 entries are 2 arrays, each deposited in both of two series (GSE115810 and GSE36389), so 79 distinct arrays were flagged. Sample-level list in Supplementary Table S2

**Supplementary Fig. S2 Dataset units with shared patients (Level 3)** Units of category "Same patients as another dataset", grouped by source, with their role in the main run; each source is represented in the consensus vote by at most one unit. 17 units in 5 sources. In 4 sources one unit votes (bold) and represents its source; the other units of the source do not vote themselves; in source GSE166466 + GSE218460, the unit that takes part in the vote (GSE166466) has no gene at adjusted p < 0.05, so this source adds nothing to the consensus. In all, 11 units do not vote themselves and 1 unit (GSE315136-GPL34382) was not analysed

**Supplementary Fig. S3 Sensitivity runs of the consensus** For each sensitivity run (run definitions in Supplementary Table S5 and Methods) and list: share of the main run’s strict consensus genes found in the run’s strict list (adjusted p < 0.05), as a line ending in a dot (orange, up list; blue, down list); text, main-run genes found and genes in the run’s list. 28 run and list pairs; share from 0.458 (With level 2, Endometrial down) to 1.000

**Supplementary Fig. S4 Ovarian consensus by kind of normal tissue** Layout as in Supplementary Fig. S3, for the two ovarian runs restricted by the kind of normal tissue of the voting units; "in both runs", genes in the strict lists of both runs. Ovarian run, fallopian-tube normals only, Ovarian down: 36 of 459 main-run genes found, 44 genes in the run, 11 genes in both runs; Ovarian run, ovary or surface-epithelium normals only, Ovarian down: 272 of 459 main-run genes found, 297 genes in the run, 11 genes in both runs; Ovarian run, fallopian-tube normals only, Ovarian up: 146 of 457 main-run genes found, 156 genes in the run, 98 genes in both runs; Ovarian run, ovary or surface-epithelium normals only, Ovarian up: 252 of 457 main-run genes found, 284 genes in the run, 98 genes in both runs

**Supplementary Fig. S5 Leave-out checks** a, Ovarian leave-two-out: share of the main run’s genes found again when two voting units are left out, for every pair (dots; orange, up list; blue, down list); horizontal lines, medians. Triangle: the pair GSE26712 + GSE29450, marked as the Birrer pair; the Birrer group (GSE18520 + GSE26712 + GSE29450 + GSE54388) is also merged into one source in a sensitivity run (Supplementary Fig. S3). Ovarian up: 136 pairs, median 0.816, minimum 0.663, maximum 0.974; Ovarian down: 136 pairs, median 0.763, minimum 0.481, maximum 0.967. b, Endometrial leave-one-source-out: share of the main run’s up (orange) and down (blue) genes kept when one of the 5 sources is left out; label, genes kept / main-run genes. GSE17025 left out: 62 of 111 up and 10 of 24 down genes kept; GSE183185 left out: 31 of 111 up and 0 of 24 down genes kept; GSE253906 left out: 58 of 111 up and 1 of 24 down genes kept; GSE327792 left out: 81 of 111 up and 4 of 24 down genes kept; GSE63678-endometrial left out: 68 of 111 up and 13 of 24 down genes kept. c, Agreement between the endometrial sources: Spearman correlation of log2FC over the genes shared by each pair (grey shade from 0, white, to 1, dark); Spearman correlation from 0.25 to 0.81 over 8,202 to 13,756 shared genes (10 pairs of sources)

**Supplementary Fig. S6 External validation: rows without a verdict test** Layout as in Fig. 4a. Descriptive rows: TCGA cervical tumours against TCGA’s own cervical normals, of which there are only 3. Sensitivity rows: tumours restricted by histotype or grade, as named in each row. Secondary rows: the Endometrial up core list, the endometrial up genes kept in all five leave-one-source-out runs (26). None of these rows has a verdict test; their verdict column reads "No verdict test", and the random-set p (M3) is descriptive. Cervical up, TCGA cervical tumours vs TCGA cervical normals: 481 of 483 measured, 304 tumours, 3 normals; Direction agreement (M1) 0.990 (95% Wilson interval 0.976 to 0.996); Background agreement 0.674; Random-set p (M3) 1/10,001; No verdict test (Descriptive). Cervical up, TCGA cervical squamous tumours vs GTEx cervix: 481 of 483 measured, 252 tumours, 14 normals; Direction agreement (M1) 0.990 (95% Wilson interval 0.976 to 0.996); Background agreement 0.661; Random-set p (M3) 1/10,001; No verdict test (Sensitivity). Cervical down, TCGA cervical tumours vs TCGA cervical normals: 498 of 508 measured, 304 tumours, 3 normals; Direction agreement (M1) 0.853 (95% Wilson interval 0.820 to 0.882); Background agreement 0.506; Random-set p (M3) 1/10,001; No verdict test (Descriptive). Cervical down, TCGA cervical squamous tumours vs GTEx cervix: 508 of 508 measured, 252 tumours, 14 normals; Direction agreement (M1) 0.839 (95% Wilson interval 0.804 to 0.868); Background agreement 0.574; Random-set p (M3) 1/10,001; No verdict test (Sensitivity). Ovarian up, TCGA ovarian serous grade G2-G4 tumours vs GTEx ovary: 456 of 457 measured, 411 tumours, 180 normals; Direction agreement (M1) 0.989 (95% Wilson interval 0.975 to 0.995); Background agreement 0.685; Random-set p (M3) 1/10,001; No verdict test (Sensitivity). Ovarian down, TCGA ovarian serous grade G2-G4 tumours vs GTEx ovary: 448 of 459 measured, 411 tumours, 180 normals; Direction agreement (M1) 0.953 (95% Wilson interval 0.929 to 0.969); Background agreement 0.570; Random-set p (M3) 1/10,001; No verdict test (Sensitivity). Endometrial up, TCGA endometrioid tumours vs GTEx uterus: 111 of 111 measured, 405 tumours, 142 normals; Direction agreement (M1) 1.000 (95% Wilson interval 0.967 to 1.000); Background agreement 0.845; Random-set p (M3) 1/10,001; No verdict test (Sensitivity). Endometrial down, TCGA endometrioid tumours vs GTEx uterus: 24 of 24 measured, 405 tumours, 142 normals; Direction agreement (M1) 1.000 (95% Wilson interval 0.862 to 1.000); Background agreement 0.812; Random-set p (M3) 70/10,001 = 0.0069993; No verdict test (Sensitivity). Endometrial up core, TCGA endometrial tumours vs GTEx uterus: 26 of 26 measured, 541 tumours, 142 normals; Direction agreement (M1) 1.000 (95% Wilson interval 0.871 to 1.000); Background agreement 0.848; Random-set p (M3) 138/10,001 = 0.013799; No verdict test (Secondary). Endometrial up core, TCGA endometrial tumours vs TCGA endometrial normals: 26 of 26 measured, 541 tumours, 35 normals; Direction agreement (M1) 1.000 (95% Wilson interval 0.871 to 1.000); Background agreement 0.810; Random-set p (M3) 44/10,001 = 0.0043996; No verdict test (Secondary). Endometrial up core, TCGA endometrioid tumours vs GTEx uterus: 26 of 26 measured, 405 tumours, 142 normals; Direction agreement (M1) 1.000 (95% Wilson interval 0.871 to 1.000); Background agreement 0.845; Random-set p (M3) 141/10,001 = 0.014099; No verdict test (Secondary)

**Supplementary Fig. S7 STRING networks of the other consensus lists** Layout as in Fig. 5c (STRING v12, confidence >= 0.700). Hub rule: a hub gene is in the top 10 of at least 3 of the 6 methods (cytoHubba-type scores: degree; maximum neighbourhood component, MNC; density of MNC, DMNC; maximal clique centrality, MCC; closeness; betweenness); a gene is in a method’s top 10 when its rank is 10 or better, and tied genes share the smallest rank number, so a top 10 can hold more than 10 genes. a, Cervical down: 238 genes with an edge and 364 edges; 10 hub genes, with 24 edges among them; b, Endometrial up: 82 genes with an edge and 1,184 edges; 10 hub genes, with 45 edges among them; c, Endometrial down: 5 genes with an edge and 3 edges; 5 hub genes, with 3 edges among them; with only 5 genes, every gene is in the top 10 of every method, so all 5 are hub genes; d, Ovarian up: 298 genes with an edge and 3,818 edges; 12 hub genes, with 66 edges among them; e, Ovarian down: 187 genes with an edge and 226 edges; 13 hub genes, with 26 edges among them; genes that are not hub genes reach degree 8, above the lowest hub degree 6, because a gene can be a hub through scores other than degree

**Supplementary Table S1.** Datasets and dataset units

**Supplementary Table S2.** Flagged samples

**Supplementary Table S3.** Histotypes

**Supplementary Table S4.** Sources per run

**Supplementary Table S5.** Run summary

**Supplementary Table S6.** Consensus genes, cervical

**Supplementary Table S7.** Consensus genes, ovarian

**Supplementary Table S8.** Consensus genes, endometrial

**Supplementary Table S9.** Robust core genes

**Supplementary Table S10.** Choice of N (sensitivity)

**Supplementary Table S11.** Ovarian leave-two-out

**Supplementary Table S12.** Endometrial leave-one-source-out

**Supplementary Table S13.** Endometrial agreement between sources

**Supplementary Table S14.** Network summary

**Supplementary Table S15.** Hub genes

**Supplementary Table S16.** Enrichment summary

**Supplementary Table S17.** g:Profiler terms

**Supplementary Table S18.** GSEA summary

**Supplementary Table S19.** Significant GSEA gene sets

**Supplementary Table S20.** External validation, per cancer

**Supplementary Table S21.** Naming and item map

## Notes

https://zenodo.org/records/24962710

### Competing Interest Statement

The authors have declared no competing interest.

### Summary of Updates

Version 2: The title was revised to match the version under consideration at Discover Oncology, whose title policy does not allow punctuation; the hyphenated terms were rephrased without change in meaning. The data availability statement was expanded to list all public databases and accession numbers, and the ethics declaration was separated into "Ethics approval" and "Consent to participate" statements. No data, results, figures or tables were changed.

