## Supplementary material for "Consensus and Robustness of Tumour versus Normal Gene Expression across Public Datasets in Three Gynaecological Cancers": Online Resource 1

### Supplementary File 1

#### Consensus and Robustness of Tumour versus Normal Gene Expression across Public Datasets in Three Gynaecological Cancers

Supplementary Figs. S1 to S7

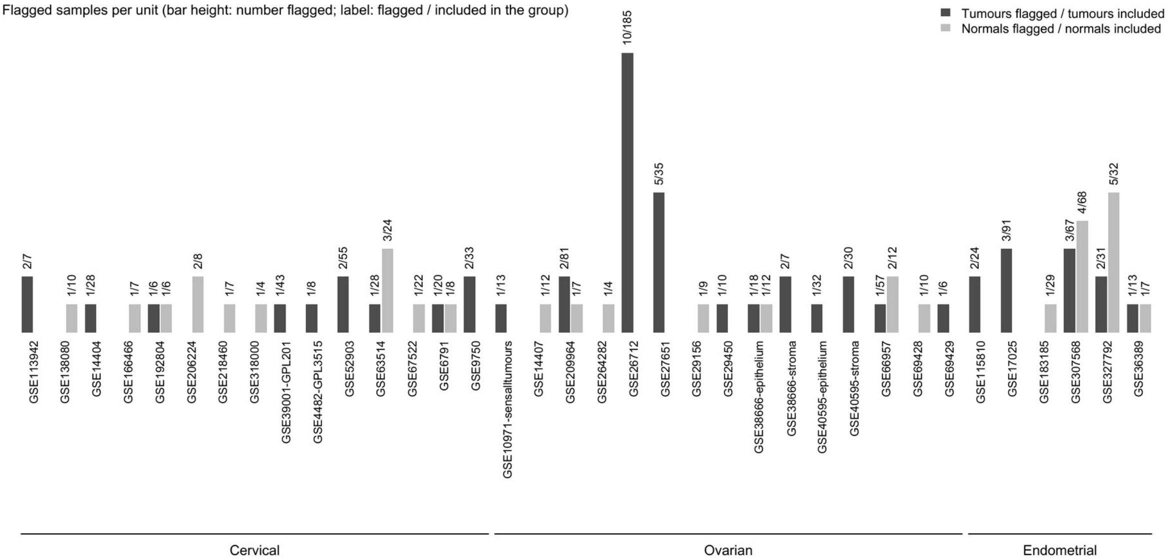



**Supplementary Fig. S1 Samples flagged by the sample quality-control screen** Within each group (tumour or normal) of at least 4 included samples of a unit, a sample is flagged when its median correlation with the other samples of its group is below the group's median of these values by more than max(4 x MAD, 0.05), where MAD is the median absolute deviation (R's stats::mad, scaled by 1.4826). Groups of fewer than 4 samples are not screened. The screen is a quality-control check only; every flagged sample was kept in the analysis. Only the 36 units with at least one flagged sample are shown (units of levels 1, 2 and 3), including 1 sample set used in a sensitivity run (GSE10971 with all 13 tumours). Bars, flagged samples per unit and group (dark grey, tumours; light grey, normals); label, flagged / included in the group. 81 flagged entries (GEO samples) in 36 units; 4 entries are 2 arrays, each deposited in both of two series (GSE115810 and GSE36389), so 79 distinct arrays were flagged. Sample-level list in Supplementary Table S2

**Cervical source: GSE166466 + GSE218460**

| | |
|---|---|
| GSE166466 | Votes; no gene at adjusted $p < 0.05$ |
| GSE218460 | Does not vote; its source is represented by GSE166466 |

**Ovarian source: GSE14407 + GSE38666**

| | |
|---|---|
| GSE14407 | Does not vote; its source is represented by GSE38666-epithelium |
| **GSE38666-epithelium** | Votes |
| GSE38666-stroma | Does not vote; its source is represented by GSE38666-epithelium |
| GSE52037 | Does not vote; its source is represented by GSE38666-epithelium |

**Ovarian source: GSE315136**

| | |
|---|---|
| **GSE315136-GPL29480** | Votes |
| GSE315136-GPL34382 | Not analysed: failed the fold-change check of the differential-expression step |

**Cervical source: GSE29570 + GSE52903 + GSE39001 (both platforms)**

| | |
|---|---|
| GSE29570 | Does not vote; its source is represented by GSE52903 |
| GSE39001-GPL201 | Does not vote; its source is represented by GSE52903 |
| GSE39001-GPL6244 | Does not vote; its source is represented by GSE52903 |
| **GSE52903** | Votes |

**Ovarian source: GSE18520 + GSE54388**

| | |
|---|---|
| **GSE18520** | Votes |
| GSE27651 | Does not vote; its source is represented by GSE18520 |
| GSE40595-epithelium | Does not vote; its source is represented by GSE18520 |
| GSE40595-stroma | Does not vote; its source is represented by GSE18520 |
| GSE54388 | Does not vote; its source is represented by GSE18520 |

Bold: the unit that votes for its source in the main run.

**Supplementary Fig. S2 Dataset units with shared patients (Level 3)** Units of category "Same patients as another dataset", grouped by source, with their role in the main run; each source is represented in the consensus vote by at most one unit. 17 units in 5 sources. In 4 sources one unit votes (bold) and represents its source; the other units of the source do not vote themselves; in source GSE166466 + GSE218460, the unit that takes part in the vote (GSE166466) has no gene at adjusted $p < 0.05$, so this source adds nothing to the consensus. In all, 11 units do not vote themselves and 1 unit (GSE315136-GPL34382) was not analysed

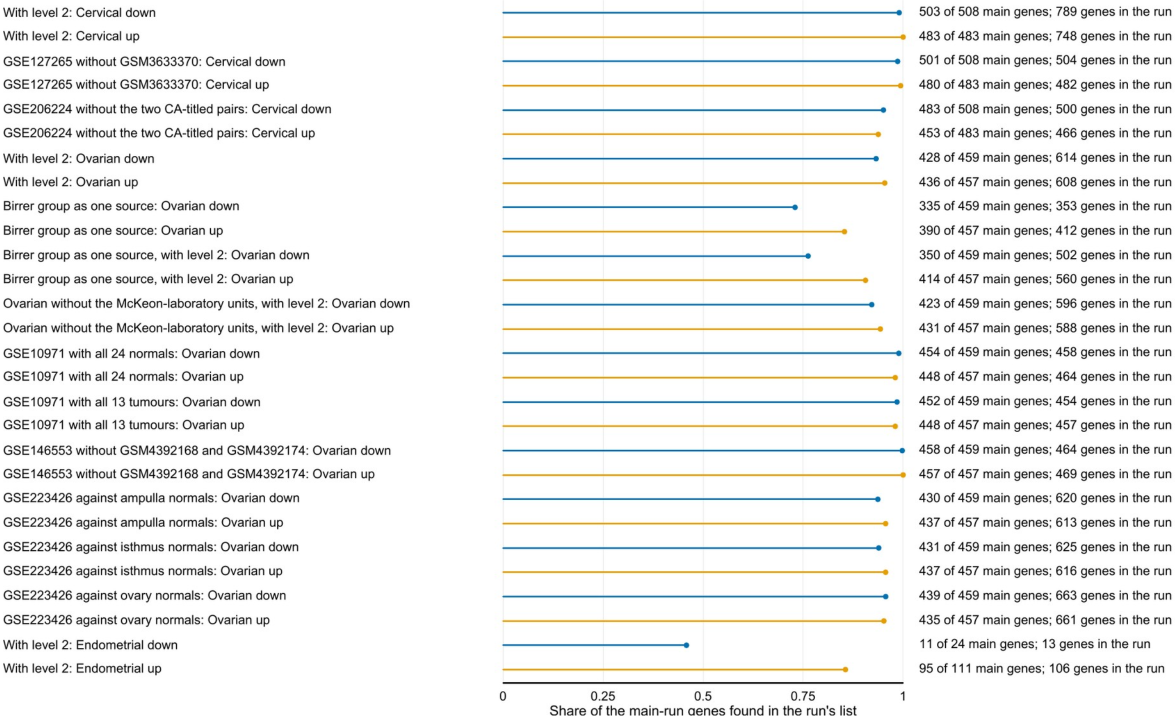


**Supplementary Fig. S3 Sensitivity runs of the consensus** For each sensitivity run (run definitions in Supplementary Table S5 and Methods) and list: share of the main run's strict consensus genes found in the run's strict list (adjusted $p < 0.05$), as a line ending in a dot (orange, up list; blue, down list); text, main-run genes found and genes in the run's list. 28 run and list pairs; share from 0.458 (With level 2, Endometrial down) to 1.000

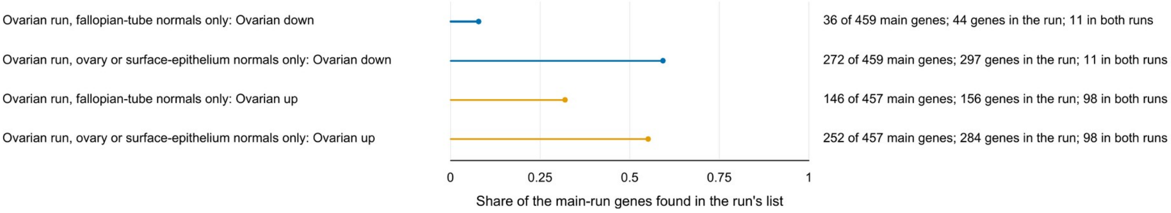


**Supplementary Fig. S4 Ovarian consensus by kind of normal tissue** Layout as in Supplementary Fig. S3, for the two ovarian runs restricted by the kind of normal tissue of the voting units; "in both runs", genes in the strict lists of both runs. Ovarian run, fallopian-tube normals only, Ovarian down: 36 of 459 main-run genes found, 44 genes in the run, 11 genes in both runs; Ovarian run, ovary or surface-epithelium normals only, Ovarian down: 272 of 459 main-run genes found, 297 genes in the run, 11 genes in both runs; Ovarian run, fallopian-tube normals only, Ovarian up: 146 of 457 main-run genes found, 156 genes in the run, 98 genes in both runs; Ovarian run, ovary or surface-epithelium normals only, Ovarian up: 252 of 457 main-run genes found, 284 genes in the run, 98 genes in both runs

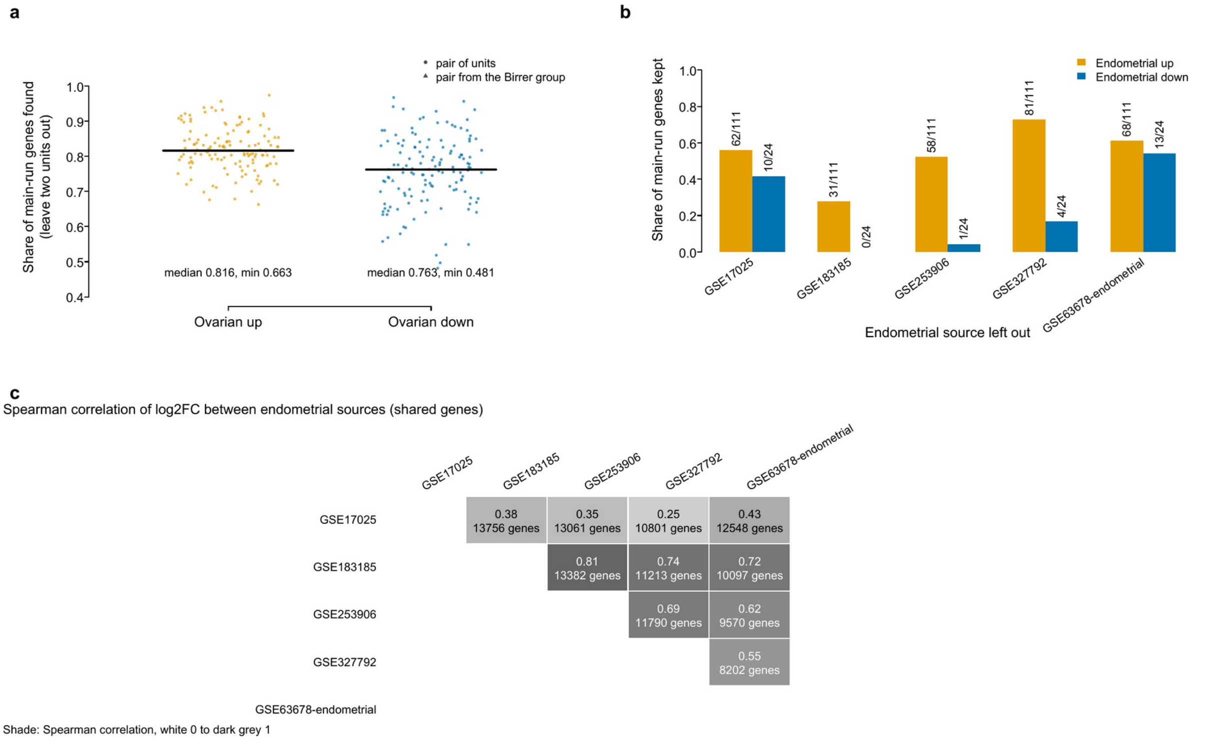


**Supplementary Fig. S5 Leave-out checks** a, Ovarian leave-two-out: share of the main run's genes found again when two voting units are left out, for every pair (dots; orange, up list; blue, down list); horizontal lines, medians. Triangle: the pair GSE26712 + GSE29450, marked as the Birrer pair; the Birrer group (GSE18520 + GSE26712 + GSE29450 + GSE54388) is also merged into one source in a sensitivity run (Supplementary Fig. S3). Ovarian up: 136 pairs, median 0.816, minimum 0.663, maximum 0.974; Ovarian down: 136 pairs, median 0.763, minimum 0.481, maximum 0.967. b, Endometrial leave-one-source-out: share of the main run's up (orange) and down (blue) genes kept when one of the 5 sources is left out; label, genes kept / main-run genes. GSE17025 left out: 62 of 111 up and 10 of 24 down genes kept; GSE183185 left out: 31 of 111 up and 0 of 24 down genes kept; GSE253906 left out: 58 of 111 up and 1 of 24 down genes kept; GSE327792 left out: 81 of 111 up and 4 of 24 down genes kept; GSE63678-endometrial left out: 68 of 111 up and 13 of 24 down genes kept. c, Agreement between the endometrial sources: Spearman correlation of log2FC over the genes shared by each pair (grey shade from 0, white, to 1, dark); Spearman correlation from 0.25 to 0.81 over 8,202 to 13,756 shared genes (10 pairs of sources)

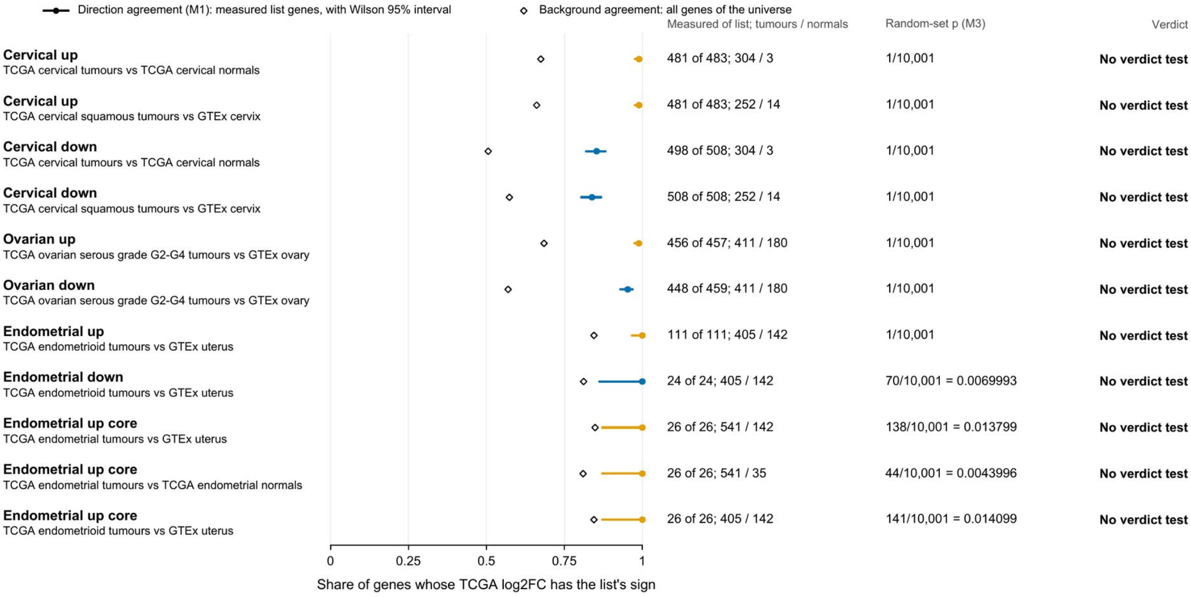


**Supplementary Fig. S6 External validation: rows without a verdict test** Layout as in Fig. 4a. Descriptive rows: TCGA cervical tumours against TCGA's own cervical normals, of which there are only 3. Sensitivity rows: tumours restricted by histotype or grade, as named in each row. Secondary rows: the Endometrial up core list, the endometrial up genes kept in all five leave-one-source-out runs (26). None of these rows has a verdict test; their verdict column reads "No verdict test", and the random-set p (M3) is descriptive. Cervical up, TCGA cervical tumours vs TCGA cervical normals: 481 of 483 measured, 304 tumours, 3 normals; Direction agreement (M1) 0.990 (95% Wilson interval 0.976 to 0.996); Background agreement 0.674; Random-set p (M3) 1/10,001; No verdict test (Descriptive). Cervical up, TCGA cervical squamous tumours vs GTEx cervix: 481 of 483 measured, 252 tumours, 14 normals; Direction agreement (M1) 0.990 (95% Wilson interval 0.976 to 0.996); Background agreement 0.661; Random-set p (M3) 1/10,001; No verdict test (Sensitivity). Cervical down, TCGA cervical tumours vs TCGA cervical normals: 498 of 508 measured, 304 tumours, 3 normals; Direction agreement (M1) 0.853 (95% Wilson interval 0.820 to 0.882); Background agreement 0.506; Random-set p (M3) 1/10,001; No verdict test (Descriptive). Cervical down, TCGA cervical squamous tumours vs GTEx cervix: 508 of 508 measured, 252 tumours, 14 normals; Direction agreement (M1) 0.839 (95% Wilson interval 0.804 to 0.868); Background agreement 0.574; Random-set p (M3) 1/10,001; No verdict test (Sensitivity). Ovarian up, TCGA ovarian serous grade G2-G4 tumours vs GTEx ovary: 456 of 457 measured, 411 tumours, 180 normals; Direction agreement (M1) 0.989 (95% Wilson interval 0.975 to 0.995); Background agreement 0.685; Random-set p (M3) 1/10,001; No verdict test (Sensitivity). Ovarian down, TCGA ovarian serous grade G2-G4 tumours vs GTEx ovary: 448 of 459 measured, 411 tumours, 180 normals; Direction agreement (M1) 0.953 (95% Wilson interval 0.929 to 0.969); Background agreement 0.570; Random-set p (M3) 1/10,001; No verdict test (Sensitivity). Endometrial up, TCGA endometrioid tumours vs GTEx uterus: 111 of 111 measured, 405 tumours, 142 normals; Direction agreement (M1) 1.000 (95% Wilson interval 0.967 to 1.000); Background agreement 0.845; Random-set p (M3) 1/10,001; No verdict test (Sensitivity). Endometrial down, TCGA endometrioid tumours vs GTEx uterus: 24 of 24 measured, 405 tumours, 142 normals; Direction agreement (M1) 1.000 (95% Wilson interval 0.862 to 1.000); Background agreement 0.812; Random-set p (M3) 70/10,001 = 0.0069993; No verdict test (Sensitivity). Endometrial up core, TCGA endometrial tumours vs GTEx uterus: 26 of 26 measured, 541 tumours, 142 normals; Direction agreement (M1) 1.000 (95% Wilson interval 0.871 to 1.000); Background agreement 0.848; Random-set p (M3) 138/10,001 = 0.013799; No verdict test

(Secondary). Endometrial up core, TCGA endometrial tumours vs TCGA endometrial normals: 26 of 26 measured, 541 tumours, 35 normals; Direction agreement (M1) 1.000 (95% Wilson interval 0.871 to 1.000); Background agreement 0.810; Random-set p (M3) 44/10,001 = 0.0043996; No verdict test (Secondary). Endometrial up core, TCGA endometrioid tumours vs GTEx uterus: 26 of 26 measured, 405 tumours, 142 normals; Direction agreement (M1) 1.000 (95% Wilson interval 0.871 to 1.000); Background agreement 0.845; Random-set p (M3) 141/10,001 = 0.014099; No verdict test (Secondary)

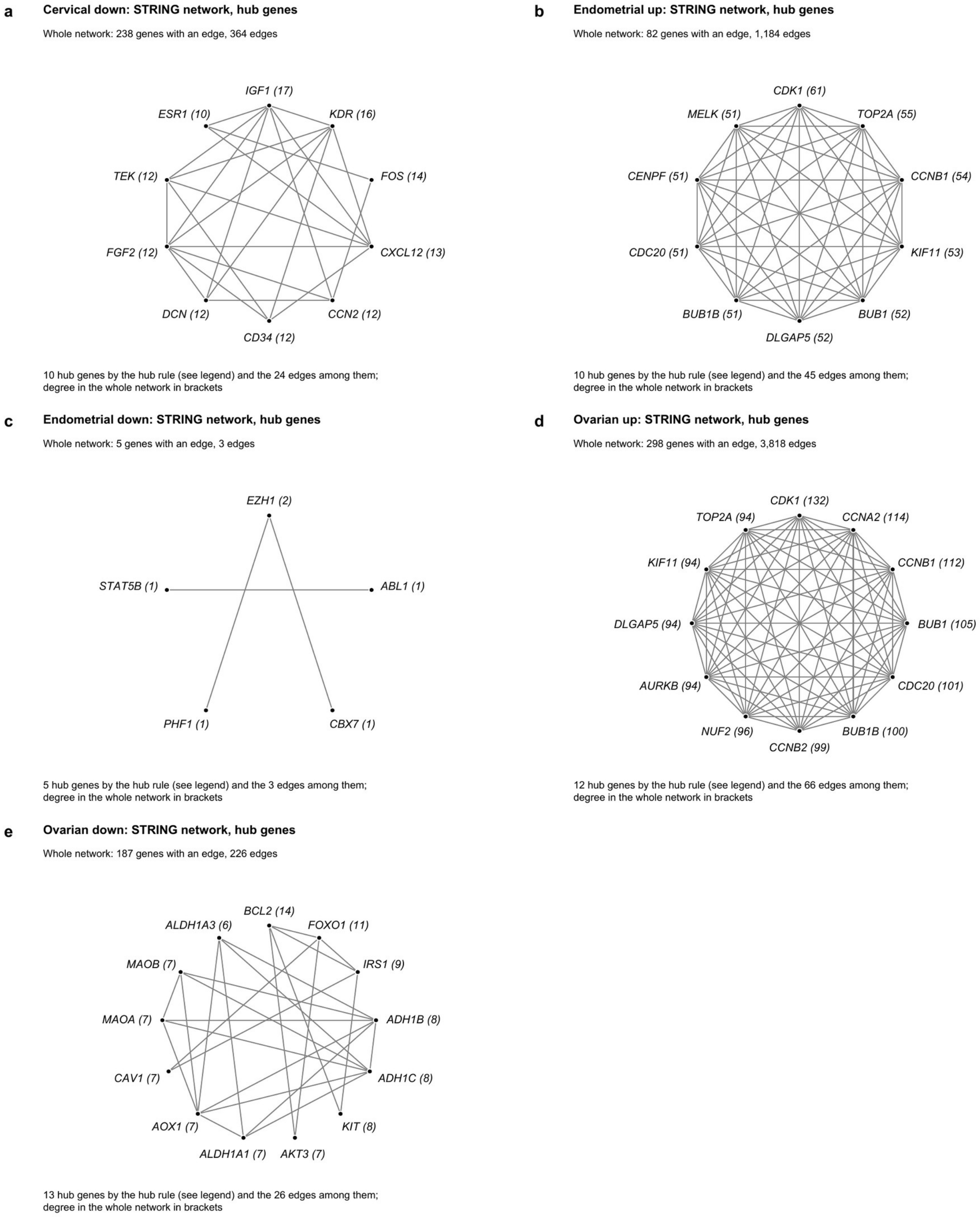


**Supplementary Fig. S7 STRING networks of the other consensus lists** Layout as in Fig. 5c (STRING v12, confidence >= 0.700). Hub rule: a hub gene is in the top 10 of at least 3 of the 6 methods (cytoHubba-type scores: degree; maximum neighbourhood component, MNC; density of MNC, DMNC; maximal clique centrality, MCC; closeness; betweenness); a gene is in a method's top 10 when its rank is 10 or better, and tied genes share the smallest rank number, so a top 10 can hold more than 10 genes. a, Cervical down: 238 genes with an edge and 364 edges; 10 hub genes, with 24 edges among them; b, Endometrial up: 82 genes with an edge and 1,184 edges; 10 hub genes, with 45 edges among them; c, Endometrial down: 5 genes with an edge and 3 edges; 5 hub genes, with 3 edges among them; with only 5 genes, every gene is in the top 10 of every method, so all 5 are hub genes; d, Ovarian up: 298 genes with an edge and 3,818 edges; 12 hub genes, with 66 edges among them; e, Ovarian down: 187 genes with an edge and 226 edges; 13 hub genes, with 26 edges among them; genes that are not hub genes reach degree 8, above the lowest hub degree 6, because a gene can be a hub through scores other than degree
